# Repeat Enrichment Analysis of sequencing Datasets (READs) identifies transcription and repair dynamics of human satellites

**DOI:** 10.64898/2026.12.26.776836

**Authors:** Veronica Marselli, Luca Corda, Elizabeth Black, Alessio Colantoni, Simona Giunta

## Abstract

Nearly half the human genome comprises DNA repeats, yet multimapping and annotation ambiguity hinder systematic analysis. We developed READs (Repeat Enrichment Analysis of sequencing Datasets), a multimapping-aware pipeline quantifying repeat-associated enrichment in short-read sequencing datasets using curated linear annotations spanning the human repeatome and gene-associated compartments. READs resolves >96% of aligned reads into unique annotation labels, enabling repeats’ genome- and chromosome-level profiling. Across public datasets spanning diverse omics, READs detected repeat-specific DNA damage responses. HSat1A and HSat1B emerge as damage hotspots with opposite dynamics of breaks signaling and repair kinetics. Nascent RNA profiling with READs revealed relative mitotic persistence of repeat transcription preceding distinct G1 trajectories across HSats, alpha-satellites and terminal repeats. READs’ chromatin state assessment uncovered uncharacterized CENPA-gamma-satellite association and JQ1-induced BRD4 accumulation at HSat1B and extended findings of subtelomeric CTCF enrichment through orthogonal haplotype-specific, locus-resolved profiling using the matched RPE1 genome. Altogether, READs provides a discovery framework for systematic human repeatome interrogation.

## Main

DNA repeats are sequences of nucleic acids occurring in multiple copies, comprising approximately half of the mammalian genome (X. Liao et al., 2023). For decades, their repetitive nature has hindered both detection and study (Cechova, 2020; Deschamps-Francoeur et al., 2020; Morrissey et al., 2024; Treangen & Salzberg, 2011), and only with the advent of long read sequencing and the completion of the first telomere-to-telomere (T2T) human genome assembly, T2T-CHM13 (Nurk et al., 2022), has repetitive DNA become fully accessible to systematic interrogation. However, this newfound accessibility has yet to translate broadly into functional genomics, where short read data still overwhelmingly predominates. Isogenomic mapping - aligning reads to a reference genome matched to the model system (Corda et al., 2025; Volpe et al., 2025) - and long read assays (Altemose, Maslan, et al., 2022; Stergachis et al., 2020) are gaining traction as approaches to overcome alignment ambiguity in repetitive regions, yet neither is routinely adopted. Consequently, enrichment analyses of DNA repeats continue to rely largely on short read technologies, giving rise to two major computational challenges.

The first is multimapping (MM): short reads originating from repetitive loci frequently align equally well to multiple near-identical genomic positions and cannot be uniquely placed (Deschamps-Francoeur et al., 2020; Morrissey et al., 2024; Treangen & Salzberg, 2011). However, discarding MM reads results in the loss of repetitive signal, whereas retaining them introduces uncertainty in genomic assignment.

The second challenge is multiannotation (MA): a single read can be associated with multiple repeat names, for two main reasons. First, RepeatMasker (RMSK) (Smit et al., 2013), among the most widely used tools for repeat annotation, does not guarantee a strictly mutually exclusive partition of the genome (Hubley et al., 2016). Since DNA sequences are matched against libraries of related repeat models, multiple models can support the same locus. Although RMSK post-processes competing hits, partially overlapping annotations can remain unresolved (Hubley et al., 2016; Smit et al., 2013). Compounding this, transposable element (TE) insertions nested within other repeats further complicate annotation boundaries (Hubley et al., 2016). Second, short reads often lack sufficient discriminating sequence to distinguish among homologous regions belonging to closely related repeat loci (Deschamps-Francoeur et al., 2020; Morrissey et al., 2024; Treangen & Salzberg, 2011). Consequently, a single read may multiannotate because its multiple mappings intersect differently annotated loci, because a single alignment overlaps multiple annotations, or both.

Existing analytical approaches to repeat analysis have addressed different aspects of these computational challenges, but none, to our knowledge, jointly addresses MM and MA while remaining generalizable across multiple assays. Common strategies range from filtering out or excluding MM reads outright (Dellino et al., 2019; Fumagalli et al., 2012; Marzec et al., 2015; Natale et al., 2017; Popay et al., 2026; Stefanova et al., 2023), to fractional counting (Criscione et al., 2014; Sidhwani et al., 2025), probabilistic assignment (Bendall et al., 2019; Jin et al., 2015; Morrissey et al., 2024; Yang et al., 2019), or random single-alignment selection (Canela et al., 2019; Choudalakis et al., 2024; Corless et al., 2023; Saayman et al., 2023). The latter, in some cases, leaves MA unresolved by counting reads in full toward multiple overlapping annotations (Choudalakis et al., 2024). Several tools are also designed specifically for RNA-seq (Bendall et al., 2019; Jin et al., 2015; Yang et al., 2019) or CUT & RUN (Sidhwani et al., 2025), limiting their direct applicability across assays. More fundamentally, existing tools generally preprocess or restructure RMSK annotations before downstream analyses (Bendall et al., 2019; Choudalakis et al., 2024; Criscione et al., 2014; Jin et al., 2015; Sidhwani et al., 2025; Yang et al., 2019), in some cases explicitly merging overlapping annotations (Yang et al., 2019; Choudalakis et al., 2024).

Here we address these gaps through a unified, easy-to-use approach. First, we constructed and curated a linear annotation of the T2T-CHM13 (v2.0) major repetitive regions, hereafter referred to as the linear repeatome, integrating multiple publicly available coordinates (Altemose, Logsdon, et al., 2022; Nurk et al., 2022; Smit et al., 2013), thus resolving MA. Second, we developed READs (Repeat Enrichment Analysis of sequencing Datasets), a pipeline that reframes MM by assigning whole-read counts based on annotation overlap against the linear annotation, enabling enrichment quantification from genome-wide compartments down to chromosome-level resolution. Although matched read-reference genomics improves base-pair-resolution accuracy (Corda et al., 2025; Pačar et al., 2026; Ranallo-Benavidez et al., 2026; Volpe et al., 2025), READs enables repeat enrichment analyses even when matched reference genomes are unavailable or nucleotide-level resolution is unnecessary. Third, we applied READs across diverse public short read assay types to validate the approach and identify new repeat-level biology. Using READs, we discovered that DNA damage hotspots are specifically located at pericentromeric HSat1 arrays, rather than at centromeres, and found that HSat1A, unlike HSat1B, is refractory to gamma-H2AX accumulation. We further found that repeat transcriptional dynamics differ from those of coding loci, maintaining relative enrichment during mitosis and then exhibiting repeat-specific profiles during the ensuing G1 phase. Finally, we identified potential repeat-specific protein interactomes, defining new biology and functions within these loci.

## Results

### A Gapless Linear Annotation of the Human Repeatome

The linear repeatome integrates publicly available T2T-CHM13 (v2.0) annotations, with curation where required, into 19 categories, grouped into peri/centromeric, sub/telomeric and gene-associated regions (Fig. 1A), with each locus assigned a single, non-overlapping annotation (Supplementary Fig. 1). Manual curation of RMSK-derived subtelomeric (*subtelo*) annotations was performed to remove numerous interstitial instances beyond chromosome-terminal ones (Supplementary Fig. 2A), resolved by restricting them to distal chromosome ends (Supplementary Fig. 2B) and enforcing non-overlap with telomeric (*telo*) regions (Supplementary Fig. 2C). CenSat annotation (Altemose, Logsdon, et al., 2022) subsumes entire acrocentric *p*-arms into pericentromeric labels, leaving chromosome-end categories absent on these chromosomes; re-annotation of their *p*-arm termini restored telomeric and, where supported, subtelomeric labels (Supplementary Fig. 3), yielding consistent chromosome-end representation across all chromosomes. Details of construction and curation of the linear annotation are provided in Methods.

**Fig. 1.**
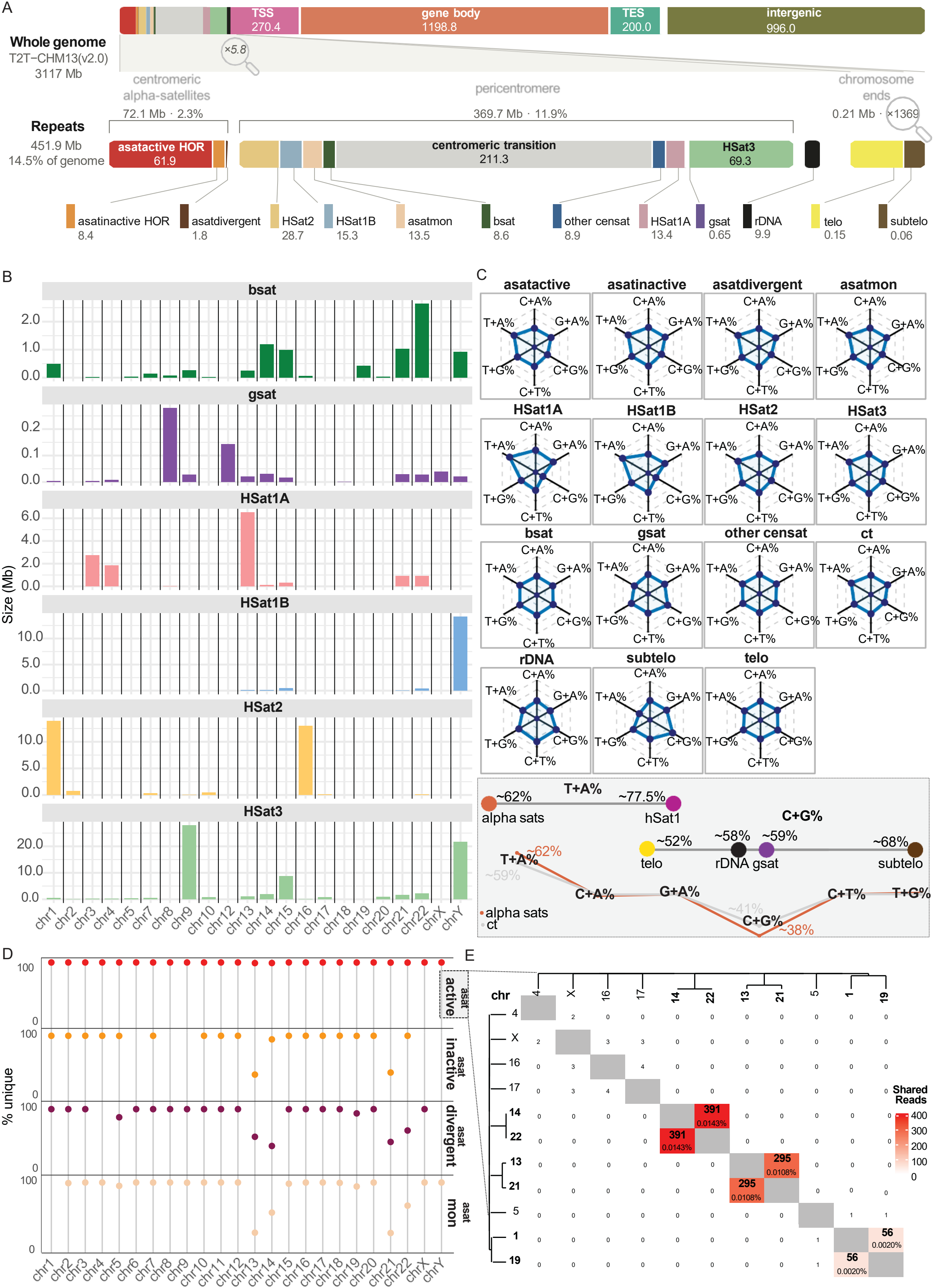
Characterization of a linear, non-overlapping human repeatome. **A**, T2T-CHM13 (v2.0) public annotations comprising the linear annotation, represented by 19 color-coded annotation categories, with colors retained throughout the study. The 19 categories were curated into a non-overlapping reference and organized into four macro-compartments: gene-associated regions, centromeric alpha-satellites, pericentromere and chromosome ends. Detailed construction and curation of the linear annotation are described in Methods. The upper bar represents the partitioning of the human genome (3117 Mb) into gene-associated regions: transcription start sites (TSS), gene bodies, transcription end sites (TES) and intergenic regions. The lower bar provides an expanded view of the linear repeatome categories, collectively accounting for 14.5% of the genome. Centromeric alpha-satellite sequences, pericentromeric repeats and ribosomal DNA (rDNA) are displayed at a 5.8-fold magnification relative to the whole-genome scale, whereas telomeric and subtelomeric sequences are magnified 1369-fold to facilitate visualization. Segment widths are proportional to the genomic coverage of each category within the respective scales. Absolute genomic coverage is reported in megabases (Mb), and percentages refer to the entire reference genome. **B,** Bar chart showing total base-pair coverage (Mb) per satellite family across individual chromosomes, restricted to satellites exhibiting major chromosome specificity. White cells indicate absence of the respective repeat on a given chromosome. **C,** Kiviat diagram showing six pairwise nucleotide-content measures (T+A, C+A, G+A, C+G, C+T and T+G) for each linear repeatome category. Bottom inset, A+T content in alpha-satellites and HSat1; G+C content in the four GC-richest repeatome categories; overlaid nucleotide-content profiles of alpha-satellites (∼62% A+T; ∼38% G+C) against centromeric transition regions (∼59% A+T; ∼41% G+C), highlighting their compositional similarity. **D,** Dot plot showing chromosome-level resolvability for each alpha-satellite class in a CHM13 WGS sample (SRR10393062; Supplementary Table 3). For each chromosome and class, resolvability represents the percentage of reads assigned to a single alpha-satellite annotation that are chromosome-specific (“unique”) among all reads of the same class aligned to that chromosome (“unique” + “shared”). Values range from 0% (no chromosome-specific reads) to 100% (complete chromosome specificity). White cells indicate absence of the corresponding alpha-satellite class from that chromosome (Supplementary Fig. 4; Supplementary Table 1). **E,** Chromosome-to-chromosome sharing of asatactive reads in the CHM13 WGS sample (SRR10393062; Supplementary Table 3). Off-diagonal cells show the number of distinct reads aligning to both chromosomes of each pair, with increasing color intensity indicating greater read sharing; white cells indicate no shared reads. Of 2739367 asatactive reads, only 0.028% aligned to two or more chromosomes; percentages shown beneath the three largest counts indicate their contribution to the total asatactive read pool. Grey diagonal cells represent the total asatactive reads associated with each chromosome and are excluded from the sharing color scale. Chromosomes were hierarchically clustered according to pairwise shared-read counts using complete linkage. Chromosomes with no reads shared with any other chromosome were excluded.

Genome-wide quantification showed the gene-associated compartment as the largest fraction of the linear annotation, followed by centromeric transition (*ct*) regions and individual peri/centromeric satellite families of comparable size (Fig. 1A; Supplementary Fig. 4; Supplementary Table 1). Among classical satellites (*HSats*), HSat3 is the largest (69.3 Mb), while active alpha-satellite (*asatactive*) arrays are 7.4 Mb smaller. Subtelomeres and telomeric regions are the smallest components of the repeatome. Repeat distribution across chromosomes ranges from present-on-all, as for asatactive and telomeres, to sharply restricted, as for HSat1B, confined mainly on acrocentric chromosomes (Fig. 1B; Supplementary Fig. 4; Supplementary Table 1). Active Higher Order Repeat (HOR) arrays constitute the core centromere, uniquely harboring functional centromere dip regions (CDRs), where the kinetochore assembles (Altemose, Logsdon, et al., 2022; Corda et al., 2025; Gershman et al., 2022). Subtelomeres, in contrast, are heterogeneously represented across chromosome arms in CHM13 (Supplementary Fig. 3A).

Nucleotide composition analysis revealed distinct compositional profiles across the linear repeatome (Fig. 1C; Supplementary Table 2). All alpha-satellites share the near-identical, expected AT-enriched profile (Chittoor & Giunta, 2024) and notably, the transition regions share a highly similar pattern. Telomeric and other pericentromeric satellites (*other censat*) are also compositionally near-identical, consistent with the mislabeling, in the source annotation, of acrocentric *p*-arm chromosome ends as “CenSat”, which we subsequently corrected (Supplementary Fig. 3). Subtelomeric sequences exhibit the highest GC content across the linear repeatome (∼68%). Conversely, among *HSats*, HSat1A/1B exhibit the highest AT content, exceeding that of alpha-satellites (Altemose, Logsdon, et al., 2022; Lopes et al., 2023).

Despite their similar bulk composition, alpha-satellites showed strong chromosome-level resolvability, as assessed using whole genome sequencing (WGS) reads from the CHM13hTERT cell line (Fig. 1D; Supplementary Table 3). The active centromeric core showed the strongest and most uniform chromosome-of-origin signature. Our data thus demonstrate that the established chromosome-specific organization of alpha-satellite arrays (Corda & Giunta, 2025; Jørgensen et al., 1986; Willard, 1985; Willard & Waye, 1987) is reflected in sequence differences sufficient to distinguish the chromosome of origin of short reads mapping to these highly repetitive regions. Examining residual cross-chromosomal sharing within the active region (Fig. 1E), we found that fewer than 3 in 10000 asatactive reads aligned to multiple chromosomes, underscoring their near-complete chromosome-level specificity (Fig. 1D). This limited sharing was rare and highly non-random, concentrated between chr14-chr22 and chr13-chr21, related alpha-satellite subfamilies (Greig et al., 1993; Jørgensen et al., 1988). Inactive (*asatinactive*), divergent (*asatdivergent*) and monomeric (*asatmon*) alpha-satellites also showed high chromosome-level resolvability, but substantially lower mean values on acrocentric chromosomes (54.3–76.7%), compared with asatactive (99.6%) (Fig. 1D).

The resulting linear repeatome therefore organizes established features of human repetitive DNA into a unified representation, providing the reference for repeat enrichment analyses with READs.

### READs: Repeat Enrichment Analysis of Sequencing Datasets

READs is a multistep computational pipeline for quantifying enrichment across the linear repeatome from short read sequencing data, with defined requirements and recommendations for optimal analysis (Supplementary Fig. 5A). It is suited to all DNA-seq and also nascent RNA assays capturing unspliced transcripts. A detailed description of the READs pipeline is provided in Methods.

Preprocessed reads are aligned to T2T-CHM13 (v2.0) in an MM-aware manner using the Subread aligner (Y. Liao et al., 2013), retaining the highest-scoring alignments per read (Fig. 2A). To select an aligner suited to highly repetitive reads, we benchmarked Subread-align and STAR (Dobin et al., 2013) using a CENPA ChIP-seq dataset (Supplementary Table 4). Increasing the Subread index repetitiveness threshold substantially improved overall mapping and MM read recovery. In contrast, STAR initially mapped only ∼25% of CENPA reads, and progressive relaxation of its seed- and alignment-search limits yielded limited improvement: ∼64% remained unmapped, while alignment speed dropped from 41.69 to 0.17 million reads per hour. Subread-align was therefore the selected alignment tool.

**Fig. 2.**
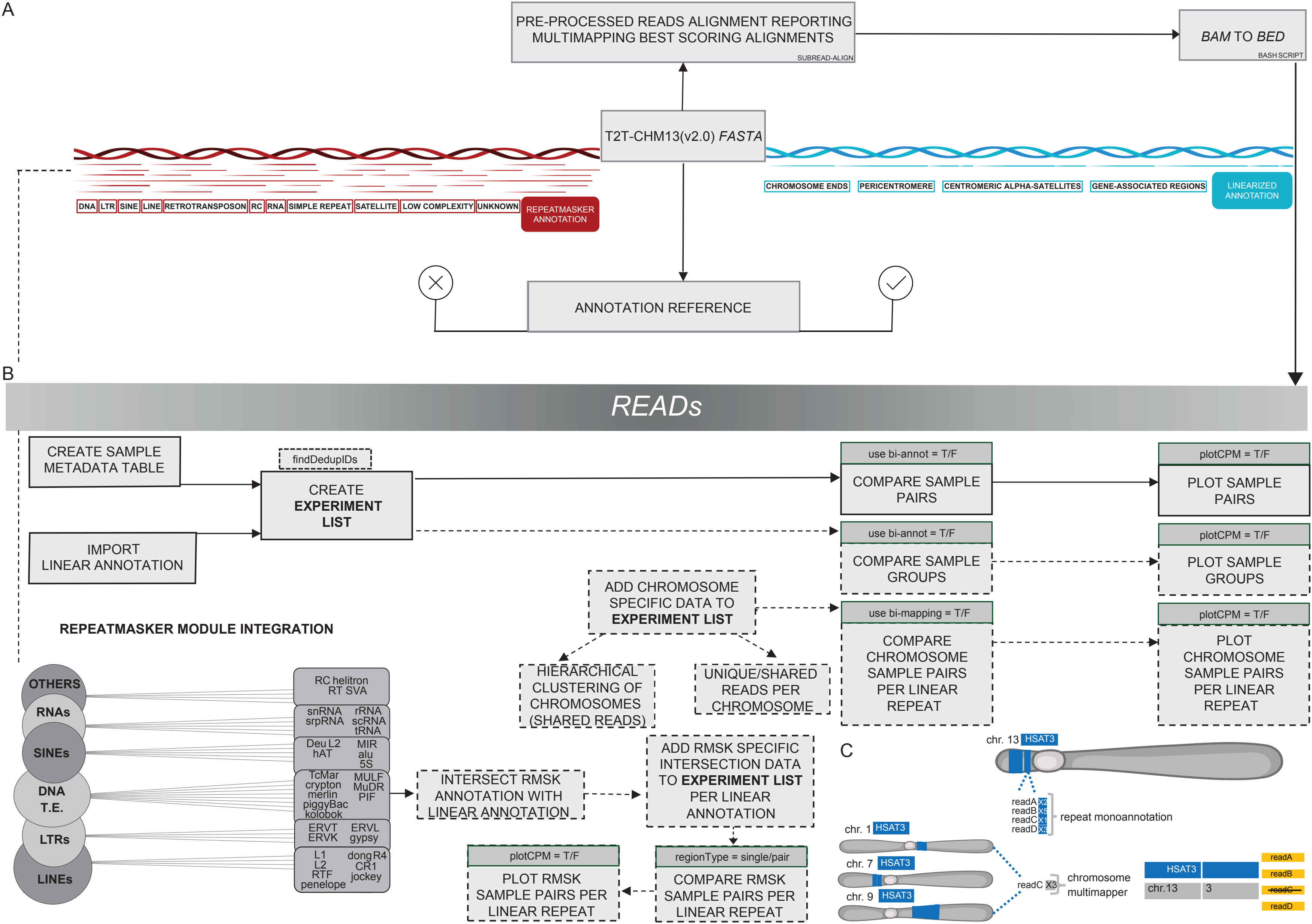
READs: a repeat-aware computational pipeline for enrichment analysis of short read sequencing data. **A**, In the pre-READs step, preprocessed sequencing reads in FASTQ format are aligned to the T2T-CHM13 (v2.0) reference genome using an MM-aware strategy that reports the best-scoring alignment positions per read with subread-align from the Subread package. The curated linear annotation (Fig. 1A) serves as the reference framework for all downstream enrichment quantification. The RMSK annotation is shown for context. BAM files are converted to BED format using a custom Bash script to reduce computational load and memory consumption. Created with BioRender (2025). **B,** In the READs R implementation, sample metadata and the linear annotation are used to construct the experiment list, in which aligned reads for each sample are optionally deduplicated (Supplementary Fig. 6) and overlapped with the linear annotation to generate mono- and bi-annotation read counts. From the experiment list, four comparison tracks are available: (i) pairwise comparisons between case(s) and control(s); (ii) group-level comparisons with biological replicates, performing replicate-aware differential analysis; (iii) chromosome-level comparisons per repeat, which require chromosome-specific data to first be added to the experiment list; and (iv) RMSK-derived comparisons per linear repeat. The first three tracks can optionally incorporate bi-annotation counts and be visualized as CPM or log2FC heatmaps. Chromosome-specific enrichment also enables two descriptive analyses: visualization of unique versus shared read counts per chromosome and chromosome x chromosome matrices based on shared multimapping reads (Fig. 1D,E). RMSK annotations, excluding blacklisted low-complexity and satellite categories, are intersected with the repeats of the linear repeatome and added to the experiment list, enabling granularity in identifying which repeat families (mainly T.E.) underlie the enrichment signal observed at an enriched linear repeat; although this track was not used in this study, it addresses a remaining blind spot of the linear repeatome framework which can be applied once enrichment at the linear repeat level has been established. Dashed boxes and lines indicate optional steps. **C,** For each repeat of the linear repeatome, mono-annotation reads are grouped by their chromosome of alignment. The cartoon illustrates the read grouping and filtering logic with an example: reads A-D align exclusively within the HSat3 annotation on chromosome 13, illustrating repeat mono-annotation. Read C additionally aligns to HSat3 instances on chromosomes 1, 7, and 9, illustrating a chromosome multimapper: a read consistent with the same repeat annotation but shared across multiple chromosomes. Because read C maps to more than two distinct chromosomes, it is not resolved into a specific chromosome pair and does not contribute to pairwise chromosome comparisons, although it is still counted as a shared signal in the overall unique/shared read classification for chromosome 13. Reads mapping to exactly one chromosome are classified as chromosome-unique; reads mapping to exactly two chromosomes are additionally resolved into pairwise chromosome combinations. Created with BioRender (2025).

Aligned reads are then overlapped with the linear annotation to generate an experiment list (Fig. 2B). READs uses case-matched controls to normalize signals and identify differentially enriched repeats. Log2 fold changes (log2FC) are visualized as heatmaps, with counts per million (CPM) as an alternative view. For treatment or time-course designs, condition-specific controls are preferable. We found that repeat profiles of ChIP-seq input control samples vary massively even within the same cell line, indicating experiment- and sample-specific baselines (Supplementary Fig. 5B). Unmatched controls may therefore yield apparent enrichment potentially driven by background differences rather than *bona fide* signal (Supplementary Fig. 5C). Controls must also provide adequate coverage of repetitive DNA. We found particularly short or technically challenging sequences, such as telomeres, to be extremely underrepresented in control samples of some datasets, potentially inflating downstream enrichment estimates (Supplementary Fig. 5D,E). READs recommends a minimum ∼70% mapping rate for control samples, as lower rates may cause incomplete or uneven repeat representation, bias background estimates and distort case-to-control ratios (Supplementary Fig. 5F).

To prevent overcounting of identical-coordinate alignments while preserving MM structure, READs implements a custom deduplication procedure (Fig. 2B; Supplementary Fig. 6). Across representative datasets, our approach (findDedupIDs()) and Picard MarkDuplicates (Picard, 2019) yielded broadly similar removal rates (Supplementary Table 5), except for CENPA ChIP-seq (∼64% vs ∼14%). This discrepancy coincided with the high MM burden of CENPA reads (Supplementary Table 4), consistent with their enrichment for highly homologous centromeric alpha-satellite sequences (Vafa & Sullivan, 1997), which increases recurrent mapping to the same repeat copies and coordinate collisions, leading to greater removal by findDedupIDs(). When at least two biological replicates are available, differential enrichment analysis uses per-observation precision weights accounting for the mean-variance relationship. Optionally, reads mapping to a single linear repeatome annotation are grouped by chromosome and classified as unique or shared. Mapping to two chromosomes is resolved into pairs, whereas mappings across more than two remain unresolved due to excessive ambiguity in their chromosomal origin (Fig. 2C).

### READs reframes MM and resolves MA to recover known and reveal novel repeat-associated enrichment patterns

The linear repeatome’s mutually exclusive architecture resolves annotation overlaps by assigning each genomic position to a single category (Supplementary Fig. 1D). To assess MA at the read level, we quantified the number of distinct annotations overlapped across each read’s genomic alignments (Fig. 3A). Across four representative ChIP-seq input control samples, >96% of reads were mono-annotated, with only negligible fractions spanning two or three annotations (Fig. 3B). By contrast, class-level RepeatMasker annotation yielded only ∼41% mono-annotated reads, leaving most repeat-overlapping reads incompatible with single assignment (Fig. 3C). We then assessed chromosome-level resolution, finding that most mono-annotated reads mapped exclusively to a single chromosome, whereas bi- or tri-chromosome mapping was rare (Fig. 3D; Supplementary Fig. 7). In line with sequence specificity (Fig. 1D,E), this mapping distribution varied by repeat family, with the highest fractions of mono-chromosome mappings observed for alpha-satellite HOR arrays and HSat2, and the lowest for rDNA (Fig. 3D). CHM13 ChIP-seq input sample consistently showed the greatest proportion of mono-chromosome restricted reads, as expected from reduced reference-mapping bias against its matched genome (Corda et al., 2025; Pačar et al., 2026; Ranallo-Benavidez et al., 2026). Distributions were highly reproducible across datasets, suggesting that READs consistently resolves mapping across cell lines and that these patterns primarily reflect repeatome architecture rather than dataset-specific effects, supporting subsequent chromosome-level analyses to mono-annotated, mono-chromosome reads (Fig. 2B,C).

**Fig. 3.**
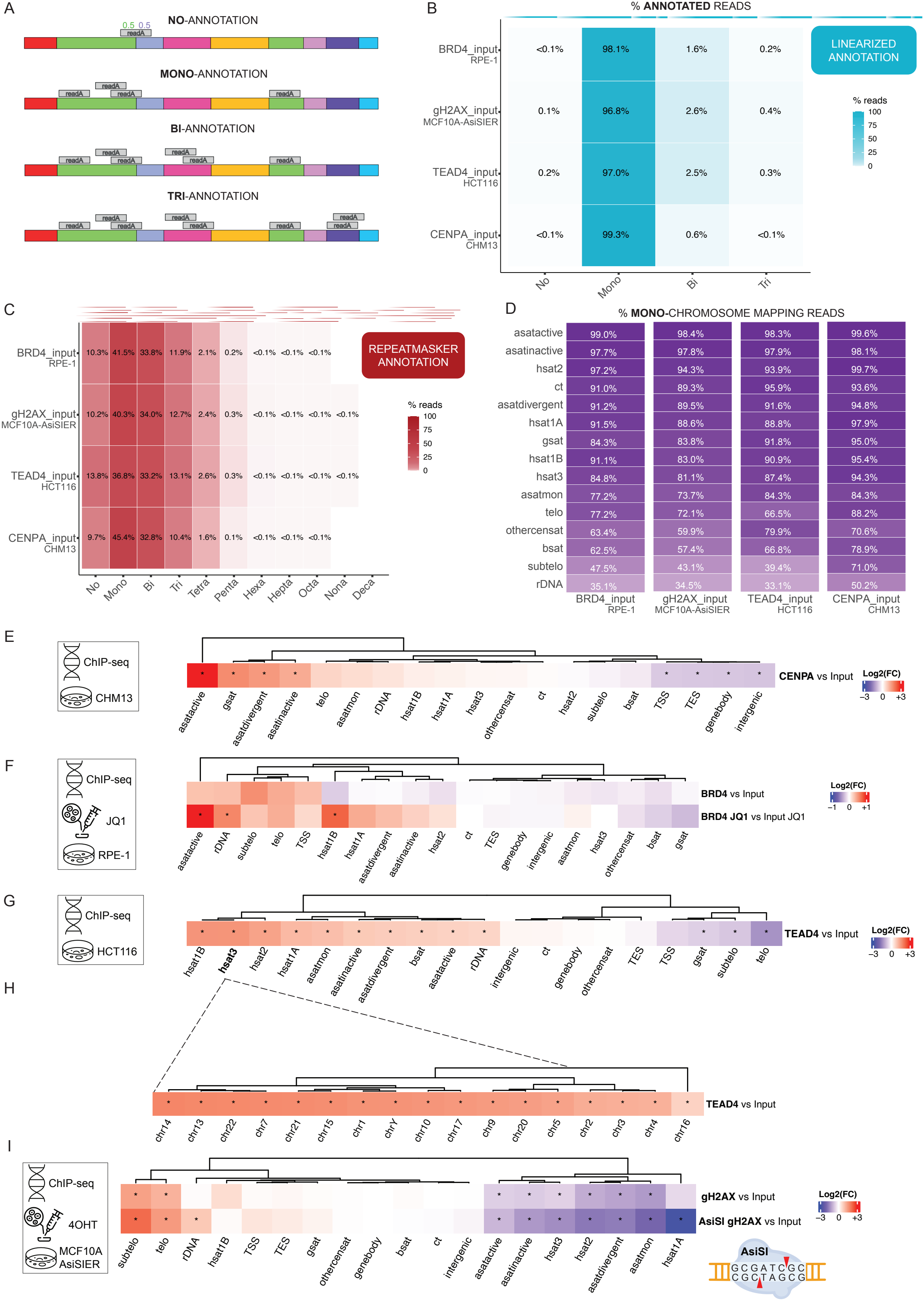
READs reframes MM, resolves MA and reveals repeat-associated enrichment patterns. **A**, Schematic representation of READs read-counting strategy. A read is considered to overlap an annotation when >50% of its length intersects the annotated interval. Reads are then classified according to the number of distinct annotation categories overlapped. MM is reframed because the same read is now evaluated at the annotation level according to the number of distinct labels it intersects, rather than by the number of genomic mappings. MA is resolved because each category of the linear annotation is a non-overlapping interval, making assignment to individual annotations unambiguous (Supplementary Fig. 1). **B,** Deduplicated reads from ChIP seq input control samples of BRD4 in RPE-1 (SRR18024441), gamma-H2AX in MCF10A-AsiSIER (SRR5136796), TEAD4 in HCT116 (SRR577956/57), and CENPA in CHM13 (SRR13278682) were intersected with the full linear annotation (19 categories; Fig. 3A). For each sample, reads were classified by the number of distinct categories they overlap. Color intensity represents the percentage of total deduplicated reads falling in each annotation. Values are displayed within each cell. **C,** Deduplicated reads from ChIP seq input control samples of BRD4 in RPE-1 (SRR18024441), gamma-H2AX in MCF10A-AsiSIER (SRR5136796), TEAD4 in HCT116 (SRR577956/57), and CENPA in CHM13 (SRR13278682) were intersected with the full RMSK genome annotation collapsed at the class level (60 categories; Fig. 3A). For each sample, reads were classified by the number of distinct RMSK class entries they overlap. Color intensity represents the percentage of total deduplicated reads falling in each category. Values are displayed within each cell. **D,** Percentage of mono-annotation reads mapping to a single chromosome (mono-chromosome) for each linear repeatome annotation, from ChIP seq input control samples of BRD4 in RPE-1 (SRR18024441), gamma-H2AX in MCF10A-AsiSIER (SRR5136796), TEAD4 in HCT116 (SRR577956/57), and CENPA in CHM13 (SRR13278682). Repeats are ordered by decreasing mono-chromosome mapping percentage. The complementary bi- and tri-chromosome mapping percentages, which together with mono-chromosome mapping account for 100% of mono-annotation reads per repeat, are shown in Supplementary Fig. 7. **E,** Heatmap displaying log2FC values between CENPA ChIP-seq replicates (n = 2) and their corresponding CHM13 input controls (n = 2) (PRJNA559484; Supplementary Table 3). Raw mono-annotation read counts across repeat and gene-associated categories of the T2T-CHM13 (v2.0) linear annotation were transformed with voom (logCPM), and the CENPA and input groups were contrasted using an unpaired linear model with empirical Bayes variance moderation (limma). Log2FC values were estimated from the fitted linear model. Colors indicate log2FC on a diverging scale centered at zero (red, enrichment; blue, depletion; range, −3 to +3). Asterisks (*) denote categories meeting the significance criteria (two-sided moderated t-test, Benjamini–Hochberg-adjusted p < 0.05 and |log2FC| > 0.58). **F,** Heatmap displaying log2FC values between (top) BRD4 ChIP-seq and its matched input control, both from untreated RPE-1 cells; and (bottom) BRD4 ChIP-seq and its matched input control, both from JQ1-treated RPE-1 cells (1 μM, 6 hours; GSE196727; Supplementary Table 3). The increased BRD4 enrichment to the centromeric alpha-satellite active region upon JQ1 treatment is in line with the “molecular glue model” of Corless et al., 2023. Log2FC values were calculated from CPM-normalized mono-annotation read counts across repeat and gene-associated categories of the T2T-CHM13 (v2.0) linear annotation. Colors indicate log2FC on a diverging scale centered at zero (red, enrichment; blue, depletion; range, −1 to +1). Asterisks (*) denote categories meeting the significance criteria (χ² test, Benjamini–Hochberg-adjusted p < 0.05 and |log2FC| > 0.58). **G,** Heatmap displaying log2FC values between TEAD4 ChIP-seq and its matched HCT116 input control (GSE32465; Supplementary Table 3). TEAD4 enrichment to HSat3 and pericentromeric region is in line with the findings of Franklin et al., 2025 and Wang et al., 2026. Log2FC values were calculated from CPM-normalized mono-annotation read counts across repeat and gene-associated categories of the T2T-CHM13 (v2.0) linear annotation. Colors indicate log2FC on a diverging scale centered at zero (red, enrichment; blue, depletion; range, −3 to +3). Asterisks (*) denote categories meeting the significance criteria (χ² test, Benjamini–Hochberg-adjusted p < 0.05 and |log2FC| > 0.58). **H,** Heatmap displaying log2FC values between TEAD4 ChIP-seq and its matched HCT116 input control. Only mono-annotation reads assigned exclusively to pericentromeric HSat3 and aligning to a single chromosome (chromosome-unique) were quantified using the chromosome-level mapping analysis (Fig. 2B,C). Color scale and significance annotation as in Fig. 3G. **I,** Heatmap displaying log2FC values between (top) gamma-H2AX ChIP-seq and its matched MCF10A-AsiSIER input control and (bottom) AsiSI-activated (4-OHT 300 nM, 2 hours) gamma-H2AX ChIP-seq and its matched MCF10A-AsiSIER input control (GSE93038; Supplementary Table 3). Log2FC values were calculated from CPM-normalized mono-annotation read counts across repeat and gene-associated categories of the T2T-CHM13 (v2.0) linear annotation. Colors indicate log2FC on a diverging scale centered at zero (red, enrichment; blue, depletion; range, −3 to +3). Asterisks (*) denote categories meeting the significance criteria (χ² test, Benjamini–Hochberg-adjusted p < 0.05 and |log2FC| > 0.58). The AsiSI recognition sequence (5’-GCGATCGC-3’) is illustrated schematically.

We next tested READs to recover known repeatome interactors. Profiling of the histone variant CENPA (Logsdon et al., 2021) provided a stringent test because centromeric chromatin is established over highly repetitive DNA and thus dominated by MM reads (Supplementary Table 4). READs recapitulated the expected concentration of CENPA at asatactive (Altemose, Logsdon, et al., 2022; Corda et al., 2025), with signal extending into asatinactive and asatdivergent regions and depletion from gene-associated regions. Unlike the AT-rich alpha satellite HOR arrays, gamma-satellites (*gsat)* are GC-rich (Fig. 1C; Supplementary Table 2), pericentromeric tandem repeats composed of divergent ∼220-bp monomers (Altemose, Logsdon, et al., 2022; J.-H. Kim et al., 2009). Nevertheless, strong CENPA enrichment was also detected at *gsat* (Fig. 3E), most prominently on chromosome 8 (Supplementary Fig. 8A), where gsat blocks lie close to the asatactive array and are interspersed with monomeric alpha-satellites (Supplementary Fig. 8B). Chromosome-specific asatmon enrichment, however, followed a distinct distribution (Supplementary Fig. 8C), arguing against continuous CENPA spreading outside its domain. Instead, gamma-satellite enrichment increased as the minimum genomic distance to active alpha-satellite arrays decreased (Supplementary Fig. 8D), suggesting that local contacts may favor ectopic CENPA deposition, particularly on chromosome 8.

We next tested additional repeat-associated features using publicly available datasets. READs successfully captured BRD4 enrichment (Nakato et al., 2023) at transcription start sites (TSSs) and centromeric asatactive arrays, the latter markedly increasing upon JQ1 treatment, consistent with the previously reported enhancement of BRD4 centromeric localization and stabilization of its interaction with CENPB (Corless et al., 2023). READs additionally identified a shift from BRD4 depletion to significant enrichment at pericentromeric HSat1B on acrocentric chromosomes following JQ1, extending this model beyond the centromeric core (Fig. 3F). TEAD4, pleiotropic transcription factor and oncogene (Hsu et al., 2022), showed a broad pericentromeric signature, with strongest enrichment across HSats - particularly HSat1B and HSat3 - together with alpha/beta-satellites and rDNA, while sharply depleted at chromosome ends (Fig. 3G). This confirms previous reports linking TEAD4 to HSat3 (Franklin et al., 2025) and pericentromeric heterochromatin (Wang et al., 2026), while extending these findings by systematically resolving its occupancy across pericentromeric satellites and identifying previously unreported enrichment at the centromeric core. Notably, HSat3 enrichment was strongest predominantly on acrocentrics, which uniquely harbor rDNA arrays (Fig. 3H; Supplementary Fig. 4; Supplementary Table 1), consistent with the proposed functional relationship between TEAD4, HSat3 and nucleolar rDNA regulation (Franklin et al., 2025). Together, these findings highlight the value of READs’ chromosome-level resolvability in refining known repeat associations and driving new discoveries.

Finally, we used gamma-H2AX profiling to monitor DNA damage occurrence rather than chromatin occupancy. AsiSI-induced double-strand breaks (DSBs) (Dellino et al., 2019) produced strong enrichment at chromosome ends and rDNA, while alpha-satellites and HSats were depleted in this system (Fig. 3I). The pattern broadly tracked the GC content across the linear repeatome (Fig. 1C; Supplementary Table 2), consistent with the GC-rich recognition sequence of AsiSI. In untreated cells, gamma-H2AX enrichment was largely restricted to sub/telomeric regions, highlighting chromosome ends as prominent sites of endogenous damage.

### Subtelomeric occupancy and haplotype-resolved distribution of CTCF

Subtelomeres are ∼60-kb, GC-rich transition regions (Fig. 1A,C) adjacent to telomeric caps (Supplementary Figs. 2,3) (Mefford & Trask, 2002; Riethman et al., 2004). Their complex architecture, comprising highly similar multicopy sequences shared across chromosome ends (Fig. 3D; Supplementary Fig. 7) (Mefford & Trask, 2002; Riethman et al., 2005), has historically hindered their accurate mapping (Riethman et al., 2005; Stong et al., 2014; Young et al., 2020). Nevertheless, READs faithfully recapitulated the previously reported subtelomeric CTCF enrichment (Stong et al., 2014), consistently observed across two independent datasets (Fig. 4A, Popay et al., 2026; Supplementary Fig. 9A, Stefanova et al., 2023), in line with its established roles in chromatin organization, TERRA transcription and telomere protection (Deng et al., 2012). By contrast, CTCF was depleted from telomeres, and across peri/centromeric satellites (Fig. 4A).

**Fig. 4.**
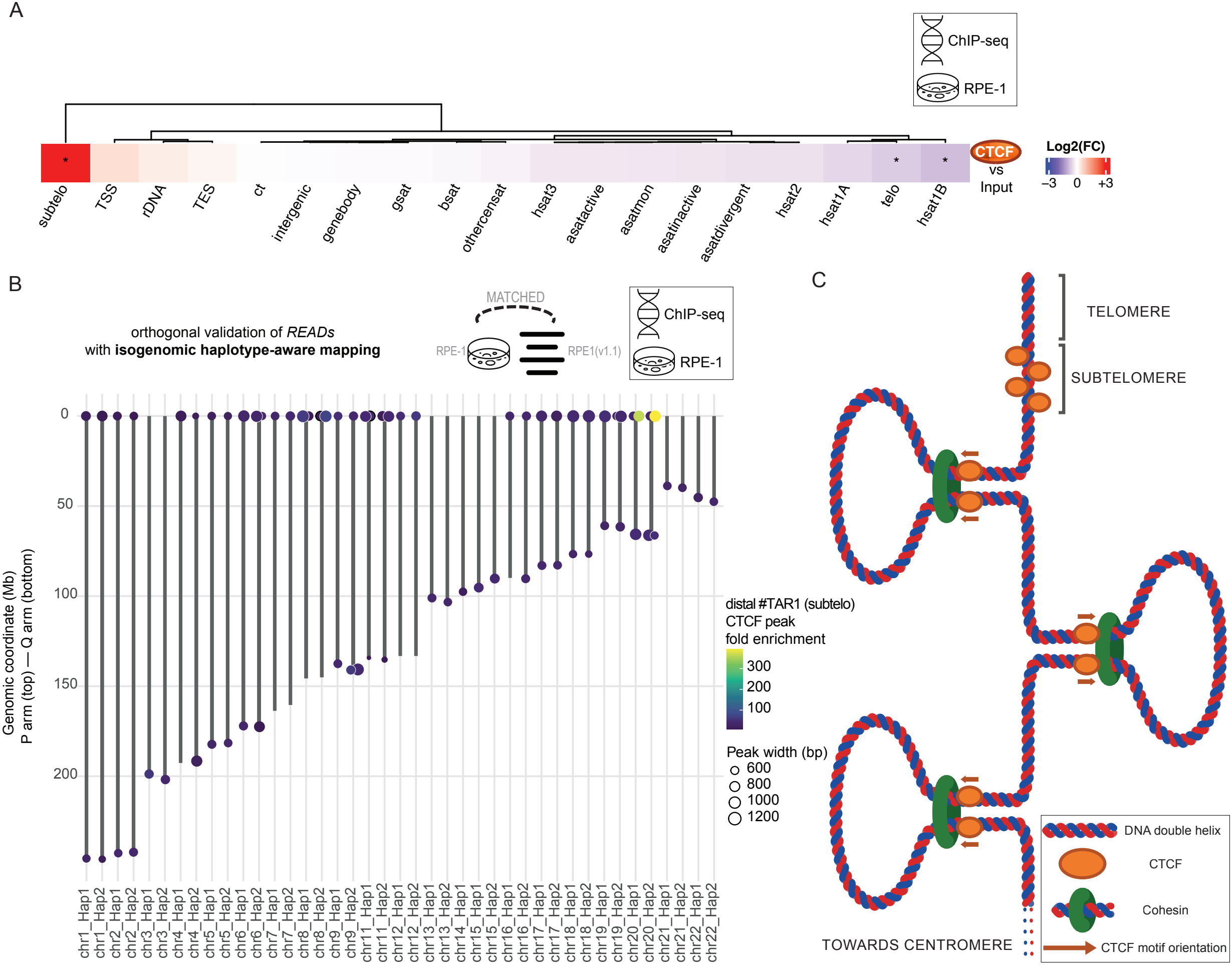
CTCF enrichment at #TAR1 subtelomeric elements. **A**, Heatmap displaying log2FC values between CTCF ChIP-seq and its matched RPE-1 input control (GSE277720; Supplementary Table 3). Log2FC values were calculated from CPM-normalized mono-annotation read counts across repeat and gene-associated categories of the T2T-CHM13 (v2.0) linear annotation. Colors indicate log2FC on a diverging scale centered at zero (red, enrichment; blue, depletion; range, −3 to +3). Asterisks (*) denote categories meeting the significance criteria (χ² test, Benjamini–Hochberg-adjusted p < 0.05 and |log2FC| > 0.58). **B,** Chromosome-wide, haplotype-resolved view of CTCF narrow peak summits overlapping distal RMSK #TAR1 elements (subtelomeric repeats), derived from the CTCF ChIP-seq dataset and its matched RPE-1 input control (GSE277720; Supplementary Table 3), aligned to the diploid RPE1 (v1.1) genome (Volpe et al., 2025). Each chromosome-haplotype is represented as a vertical backbone; *p-*arm is at top and *q*-arm at bottom. Peaks are displayed as single points positioned at the peak summit coordinate. Point fill color reflects peak fold enrichment on a continuous viridis scale; point size reflects peak width in base pairs. Multiple points on a single arm indicate multiple discrete #TAR1-associated peaks whose summits are separated by distances that appear negligible at this scale. Absence of a point indicates either lack of a statistically significant CTCF narrow peak overlapping distal #TAR1 at that locus, or absence of distal #TAR1 annotation from the source data, which largely coincided with those identified during curation of the T2T-CHM13 (v2.0) linear repeatome (Supplementary Fig. 3A), likely reflecting the known difficulty of annotating highly duplicated and divergent subtelomeres ( Riethman et al., 2005; Mefford & Trask, 2002; Stong et al., 2014) **C,** CTCF (orange circle) is shown at chromatin loop anchors in its well-established role in cohesin-mediated (green ring) loop organization (Popay et al., 2026; Rao et al., 2014), with convergently oriented CTCF motifs defining loop boundaries. The increased density of CTCF toward the subtelomeric regions reflects its strong enrichment observed with READs (Fig. 4A; Supplementary Fig. 9A) and isogenomic haplotype-aware mapping (Fig. 4B) of the CTCF ChIP-seq relative to the matched RPE-1 input control (GSE277720; Supplementary Table 3). CTCF is known to be enriched at subtelomeres, where it has been implicated in TERRA transcription regulation and chromosome ends protection (Deng et al., 2012). The cartoon is intended as a conceptual summary of the data.

Because subtelomeres are highly polymorphic and structurally variable, and thus susceptible to reference mismatch (Linardopoulou et al., 2005; Riethman et al., 2005; Young et al., 2020), we orthogonally validated READs through isogenomic mapping using the phased, cell-line matched RPE1 reference assembly (Corda et al., 2025; Volpe et al., 2025). This confirmed the subtelomeric CTCF enrichment (Fig. 4B), with peaks across most chromosome arms in both haplotypes. Chromosome 20*p* was a notable outlier, reaching ∼364-394-fold enrichment and showing the strongest haplotype divergence. Stringent filtering for haplotype-discriminating alignments markedly reduced subtelomeric peak detection, consistent with extensive inter-haplotype sequence conservation, yet retained the chr20*p* signal as the strongest enrichment (Supplementary Fig. 9B). Notably, chr20*p* is among the few chromosome ends proposed to harbor two TERRA TSSs, suggesting a potentially more complex subtelomeric regulatory architecture (Hsieh et al., 2025). Several arms also harbored additional proximal peaks, located on average ∼168 kb from their distal counterparts and showing comparable or greater enrichment.

As READs is most informative for repeat-associated signals, we complemented the subtelomeric enrichment analysis by also investigating the widespread binding of CTCF across the genome (T. H. Kim et al., 2007): isogenomic peaks were found non-uniformly along chromosome arms, with broadly conserved haplotype-level distributions and distinct chromosome-specific patterns of peak density and spacing (Supplementary Fig. 9C). Together, these analyses place the pronounced subtelomeric accumulation of CTCF within its broader genome-wide distribution (Fig. 4C), consistent with its established role at cohesin-dependent loop boundaries and in higher-order chromatin organization (Popay et al., 2026; Rao et al., 2014).

### READs reveals dynamic DNA damage responses at human satellite repeats

Although repetitive DNA is among the most damage-prone and repair-challenging fraction of the genome (Balzano et al., 2021; Black & Giunta, 2018; Di Tommaso et al., 2026; Giunta, 2026), its systematic interrogation by short read sequencing has long been hampered by ambiguous mapping (Cechova, 2020; Deschamps-Francoeur et al., 2020; Morrissey et al., 2024; Treangen & Salzberg, 2011). With READs, we interrogated the linear repeatome across distinct contexts of DNA damage and genome instability (Fig. 5).

**Fig. 5.**
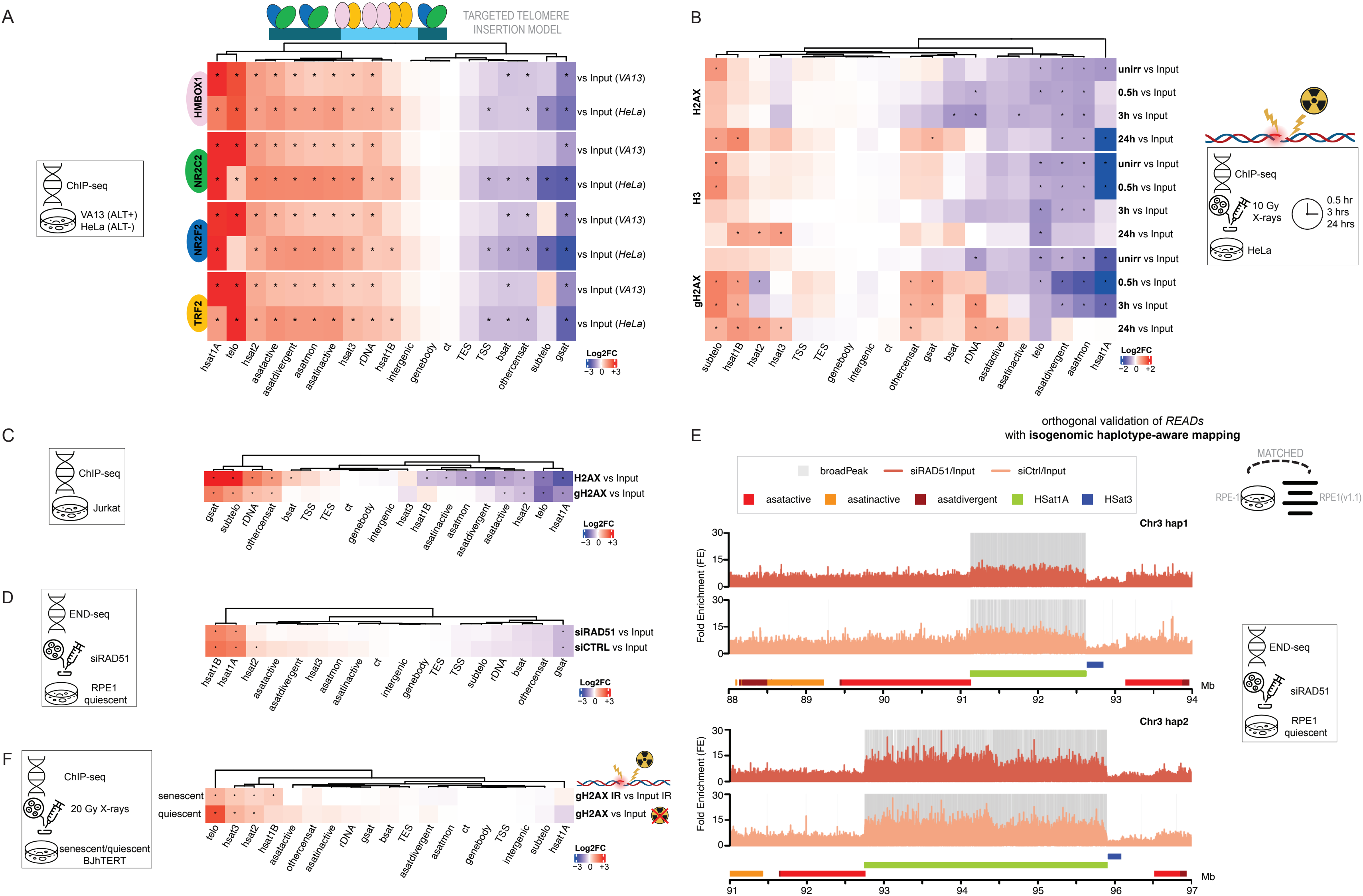
DNA damage at repetitive satellite DNA. **A**, Heatmap displaying log2FC values between HMBOX1, NR2C2, NR2F2, TRF2 ChIP-seq and their matched VA13 and HeLa input control (GSE46237; Supplementary Table 3). Log2FC values were calculated from CPM-normalized mono-annotation read counts across repeat and gene-associated categories of the T2T-CHM13 (v2.0) linear annotation. Colors indicate log2FC on a diverging scale centered at zero (red, enrichment; blue, depletion; range, −3 to +3). Asterisks (*) denote categories meeting the significance criteria (χ² test, Benjamini–Hochberg-adjusted p < 0.05 and |log2FC| > 0.58). Cartoon depicts the canonical ALT-specific targeted telomere insertion model (Marzec et al., 2015); created with BioRender (2025). **B,** Heatmap displaying log2FC values between H2AX, H3 and gamma-H2AX ChIP-seq and their common HeLa input control in unirradiated cells and at 0.5 h, 3 h and 24 h after 10 Gy IR (GSE60526; Supplementary Table 3). Two samples were analysed for unirradiated gamma-H2AX and H2AX at 3 h post-IR (n = 2 each), and one sample for each remaining condition, including the input (n = 1). Raw mono-annotation read counts across repeat and gene-associated categories of the T2T-CHM13 (v2.0) linear annotation were transformed with voom (logCPM). A single linear model was fitted across all 15 samples, and each ChIP condition was contrasted against the common input using limma with empirical Bayes variance moderation. Colors indicate log2FC on a diverging scale centered at zero (red, enrichment; blue, depletion; range, −2 to +2). Asterisks (*) denote categories meeting the significance criteria (two-sided moderated t-test, Benjamini–Hochberg-adjusted p < 0.05 and |log2FC| > 0.58). Cartoon illustrates IR-induced DSBs; created with BioRender (2025). **C**, Heatmap displaying log2FC values between (top) H2AX ChIP-seq and its matched Jurkat input control and (bottom) gamma-H2AX (untreated) ChIP-seq and the same matched Jurkat input control (GSE25577; Supplementary Table 3). Log2FC values were calculated from CPM-normalized mono-annotation read counts across repeat and gene-associated categories of the T2T-CHM13 (v2.0) linear annotation. Colors indicate log2FC on a diverging scale centered at zero (red, enrichment; blue, depletion; range, −3 to +3). Asterisks (*) denote categories meeting the significance criteria (χ² test, Benjamini–Hochberg-adjusted p < 0.05 and |log2FC| > 0.58). **D**, Heatmap displaying log2FC values between (top) siRAD51 (96h in quiescent RPE-1 cells) END-seq and its matched RPE-1 input control and (bottom) siCTRL (96h in quiescent RPE-1 cells) END-seq and the same matched RPE-1 input control (PRJNA885500; Supplementary Table 3). Log2FC values were calculated from CPM-normalized mono-annotation read counts across repeat and gene-associated categories of the T2T-CHM13 (v2.0) linear annotation. The telomeric category was excluded from the mono-annotation counts prior to CPM normalization and multiple-testing correction and is therefore not displayed because mono-annotation telomeric reads are virtually absent from the input control sample (Supplementary Fig. 5D,E). Read-to-annotation assignment was performed on the full linear annotation. Colors indicate log2FC on a diverging scale centered at zero (red, enrichment; blue, depletion; range, −3 to +3). Asterisks (*) denote categories meeting the significance criteria (χ² test, Benjamini–Hochberg-adjusted p < 0.05 and |log2FC| > 0.58). **E,** Chromosome 3 HSat1A region in RPE1 (v1.1) haplotype 1 (top; chr3_hap1:88,000,000-94,000,000) and haplotype 2 (bottom; chr3_hap2:91,000,000-97,000,000). Tracks show END-seq fold enrichment over the matched RPE-1 input control for siCTRL and siRAD51 (PRJNA885500; Supplementary Table 3), computed with MACS3. Grey shading indicates significantly enriched broad peaks (q < 0.01). Annotations of the repetitive arrays of interest are shown below the tracks. **F**, Heatmap displaying log2FC values between (top) gamma-H2AX (20gy IR in senescent BJhTERT cells) ChIP-seq and its matched senescent 20 gy IR BJhTERT input control and (bottom) gamma-H2AX (untreated quiescent BJhTERT cells) ChIP-seq and its matched quiescent untreated BJhTERT input control (GSE35884; Supplementary Table 3). Log2FC values were calculated from CPM-normalized mono-annotation read counts across repeat and gene-associated categories of the T2T-CHM13 (v2.0) linear annotation. Colors indicate log2FC on a diverging scale centered at zero (red, enrichment; blue, depletion; range, −3 to +3). Asterisks (*) denote categories meeting the significance criteria (χ² test, Benjamini–Hochberg-adjusted p < 0.05 and |log2FC| > 0.58). Cartoon illustrates IR-induced DSBs; created with BioRender (2025).

We first examined targeted telomere insertion (TTI), an ALT-specific pathway in which NR2C/F nuclear receptors promote the insertion of telomeric DNA at ectopic genomic sites, potentially inducing local fragility (Marzec et al., 2015). Consistent with this interaction, NR2C/F and the telomeric factors TRF2 and HMBOX1, showed broad co-enrichment across the linear repeatome (Fig. 5A). Telomeres displayed the strongest TRF2 enrichment in both ALT states, whereas NR2C/F showed preferential telomeric enrichment in ALT+ cells, consistent with their recruitment by telomeric variant repeats (Conomos et al., 2012; Marzec et al., 2015). Notably, outside telomeres this pattern reversed, with NR2C/F-telomeric-factors co-enrichment shifting preferentially towards ALT- cells across peri/centromeric HSats and alpha-satellites. HSat1A remained the strongest NR2C/F hotspot in both backgrounds, while alpha-satellite co-enrichment encompassed both the active core and surrounding monomers, recapitulating telomere-centromere interplay (Bhargava et al., 2026; Mendez-Bermudez et al., 2018; Simonet et al., 2011) and extending a fragility-associated molecular interaction into centromeric repeats.

We next resolved the temporal dynamics of repeat-specific DSB responses following ionizing radiation (Natale et al., 2017), using gamma-H2AX as a marker of DSB-flanking chromatin (Rogakou et al., 1998), alongside H2AX and H3 to contextualize substrate availability and nucleosome occupancy, respectively. Where Natale et al., (2017) described a broad temporal shift from euchromatic to heterochromatic gamma-H2AX, READs revealed that collapsing repeats into a generic heterochromatic compartment obscures distinct DNA damage response (DDR) kinetics (Fig. 5B). These repeat-specific effects may in part reflect underlying structural differences, as repetitive DNA can adopt non-B secondary structures that challenge DNA repair (Balzano et al., 2021; Chittoor & Giunta, 2024). Subtelomeres and gsat responded rapidly, with gamma-H2AX enrichment decreasing at 24h post-irradiation (IR), potentially reflecting DNA break resolution (Kinner et al., 2008; Sharma et al., 2015). The early gamma-satellite response is consistent with its unusually permissive and dynamic chromatin state (J.-H. Kim et al., 2009). Subtelomeres additionally showed progressive H3 loss, suggesting accompanying chromatin remodeling. Consistent with previous observations of delayed gamma-H2AX resolution in pericentromeric satellite-associated chromatin (Natale et al., 2018), HSat2 and HSat3 showed predominantly late gamma-H2AX enrichment, indicative of hard-to-repair loci. HSat1B exhibited early gamma-H2AX accumulation that persisted at 24h post-IR, accompanied by H2AX/H3 enrichment. By contrast, HSat1A remained gamma-H2AX-depleted throughout, concomitant with broadly poor H2AX/H3 occupancy. Thus, DDR kinetics are stratified by repeat identity rather than by chromatin state alone.

To assess whether limited H2AX availability contributes to the persistent gamma-H2AX depletion at HSat1A, we applied READs to both targets from unirradiated cells (Seo et al., 2012) (Fig. 5C). HSat1A showed the strongest H2AX depletion and persistently low gamma-H2AX levels, significantly below background, whereas HSat1B showed weak gamma-H2AX enrichment, confirming their divergent profiles and suggesting substrate limitation at HSat1A. Moreover, READs recapitulated the reported subtelomeric enrichment of both species (Seo et al., 2012), while resolving their depletion at telomeric repeats. Gsats exhibited the strongest H2AX and gamma-H2AX enrichment, contrasting with predominantly depleted peri/centromeric satellites and again concordant with their reported plastic and accessible chromatin state (J.-H. Kim et al., 2009). Both histones were enriched at rDNA, in agreement with their previously described association with endogenous rDNA breakage (Tchurikov et al., 2016).

We next profiled endogenous DSBs by applying READs to END-seq from quiescent RPE-1 cells following RAD51 depletion or non-targeting siRNA treatment (Saayman et al., 2023)(Fig. 5D). Notably, despite their contrasting gamma-H2AX profiles, both HSat1A/1B emerged as the dominant DSB enriched repeats in both conditions, with weaker HSat2 enrichment in the control, identifying these specific pericentromeric satellite families as major sites of endogenous breakage, without the observable RAD51-dependent increase at active centromeric HORs that has been reported (Saayman et al., 2023). Apparent telomeric enrichment was excluded from interpretation owing to the near absence of telomeric reads in the matched input control sample for this specific dataset, irrespective of trimming stringency or deduplication (Supplementary Fig. 5D,E).

We next took advantage of the RPE1 reference genome (Volpe et al., 2025) to confirm the READs-defined DSB landscape (Fig. 5D). We found near-perfect concordance of enrichment, which was maintained at haplotype resolution following isogenomic alignment to the matched phased assembly (Fig. 5E; Supplementary Fig. 10). We first focused on chromosome 3, which contains a large HSat1A block in both haplotypes. END-seq signal showed a sharp enrichment of DNA breaks highly specific to HSat1A, losing comparable enrichment in the adjacent alpha-satellite array or HSat3 block (Fig. 5E). siRAD51 and control signals remained comparable, supporting the absence of increased DSBs following RAD51 depletion. A similarly restricted pattern of DSB enrichment was observed at the large HSat1A array on chromosome 4, with no detectable significant enrichment in the flanking regions (Supplementary Fig. 10A). Notably, fold enrichment was slightly lower in haplotype 2, and significantly enriched broad peaks were detected only in haplotype 1, suggesting potential haplotype-specific damage or differential resolution. To additionally validate the HSat1B and HSat2 enrichment, we assessed the corresponding arrays on chromosomes 15 and 1 of the RPE1 genome, respectively (Supplementary Fig. 10B,C). HSat1B exhibited significant enrichment under both conditions, whereas HSat2 enrichment was predominant in siCTRL, again in direct agreement with READs (Fig. 5D).

Having validated the READs-defined DSB enrichment at both HSat1A/1B in G0-arrested cells, we next investigated whether their divergent gamma-H2AX profiles persisted in this state, by running READs on gamma-H2AX ChIP-seq from quiescent and irradiation-induced senescent fibroblasts (Fumagalli et al., 2012)(Fig. 5F). Importantly, HSat1A/1B displayed opposing trends in quiescence. HSat2 and HSat3 exhibited enrichment in both conditions, in agreement with their reported association with gamma-H2AX during senescence (Mendez-Bermudez et al., 2022). Moreover, READs recapitulated the reported telomeric gamma-H2AX accumulation in senescent fibroblasts (Fumagalli et al., 2012), while resolving the basal repeat-specific landscape in non-irradiated quiescent cells, revealing even stronger relative enrichment at telomeric repeats.

### READs reveals cell cycle-dependent transcriptional dynamics of satellite nascent RNAs

We next extended READs to RNA datasets to demonstrate its use in transcriptional profiling. We assessed nascent transcription by analyzing publicly available PRO-seq data which capture RNA synthesis from transcriptionally engaged polymerases before post-transcriptional processing and RNA stability shape steady-state abundance (Mahat et al., 2016). We analysed a synchronized HeLa PRO-seq series including mitosis and eight post-mitotic timepoints through late G1 and early replication (Hoyt et al., 2022; Posakony et al., 1977) which resolved cell-cycle-dependent transcription across the linear repeatome (Fig. 6A,B). In the absence of a suitable control sample, CPM values calculated from mono-annotated reads were used descriptively to track within-category temporal dynamics. CPM magnitudes varied substantially across categories and broadly tracked annotation size (Fig. 1A), although exceptions such as rDNA indicated that genomic span alone did not account for category-level PRO-seq signal. Because CPM normalize each category to the total mono-annotated reads within the same sample, mitotic signal was interpreted as relative enrichment rather than absolute transcriptional induction, particularly given the global reduction in nascent transcription during mitosis (Hoyt et al., 2022; Hsiung et al., 2016; Palozola et al., 2017). Genic regions recapitulated the expected mitotic attenuation and post-mitotic recovery of transcription (Hsiung et al., 2016; Palozola et al., 2017): gene bodies and TES showed a very early-G1 rise, whereas TSS signal progressively increased through G1 and peaked towards late G1. In contrast, all repeat categories except telomeres showed peak relative PRO-seq signal during mitosis.

**Fig. 6.**
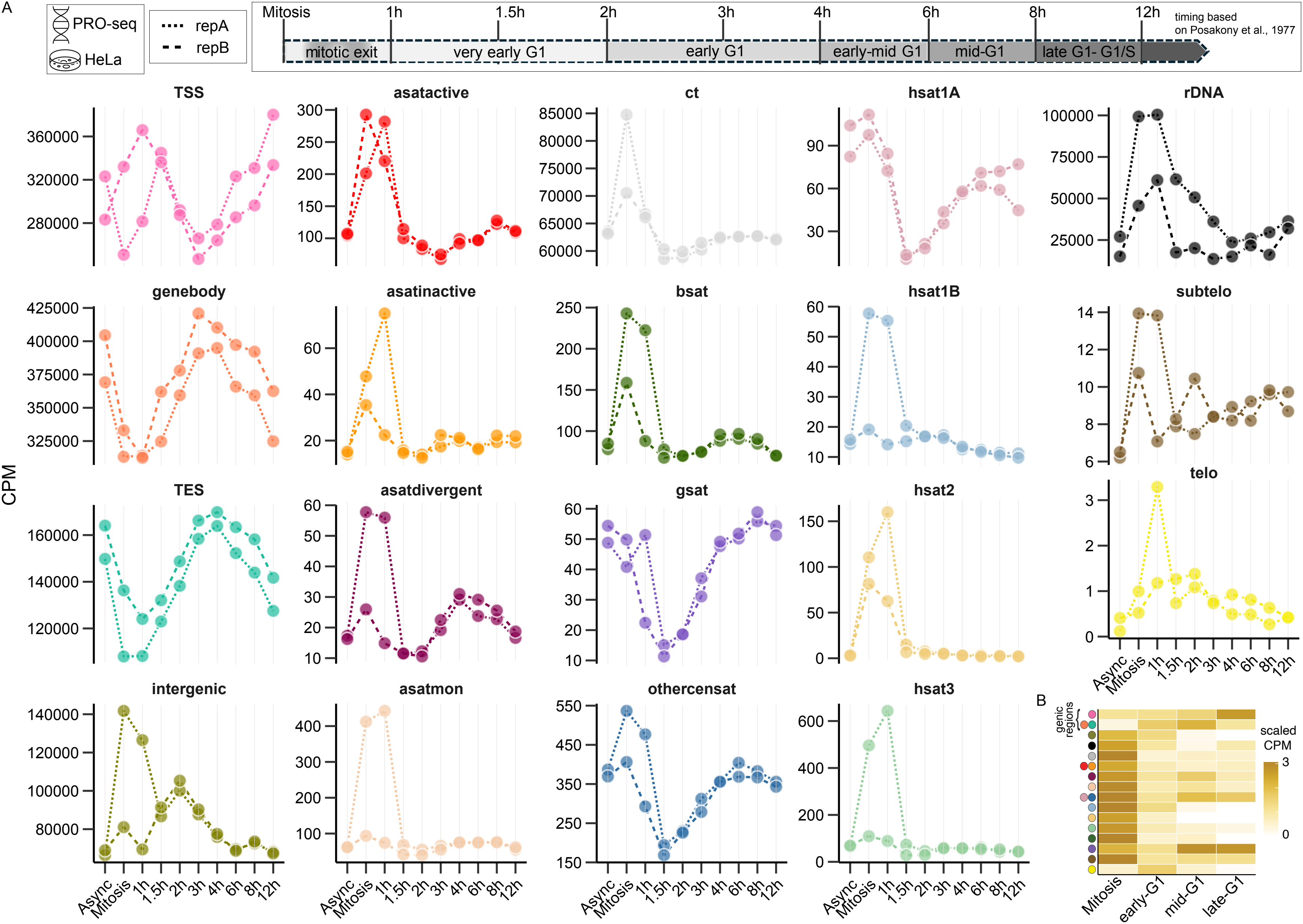
Cell cycle-resolved nascent transcription profiles across repetitive satellite DNA and gene-associated categories. **A**, Line plots displaying mono-annotated PRO-seq signal across repeat and gene-associated categories of the T2T-CHM13 (v2.0) linear annotation throughout the HeLa cell cycle, including asynchronous cells, mitosis and eight post-mitotic timepoints from 1 to 12h (GSE179576; Supplementary Table 3). In the absence of a suitable matched control, category-level mono-annotation counts were normalized to counts per million (CPM) relative to the total mono-annotated read count in each sample. CPM therefore captures within-category temporal dynamics after library-size normalization but does not account for annotation length. During mitosis, elevated CPM indicates that a category contributes a larger fraction of the remaining PRO-seq signal but does not necessarily reflect increased absolute mitotic transcription. Each category is displayed on an independent y-axis scale; dotted and dashed lines indicate replicates A and B, respectively. Cell-cycle stages assigned to each timepoint, based on published HeLa timing (Posakony et al., 1977), are indicated in the schematic above. **B,** Heatmap summarizing the relative temporal dynamics of PRO-seq CPM profiles across genomic categories during mitotic exit and G1 progression. For each genomic category and replicate, CPM values were independently min-max scaled to 0-3 across mitosis and eight post-mitotic time points, excluding asynchronous samples. Scaled values were averaged with equal weight within early G1 (1, 1.5, 2, 3 and 4h) and mid G1 (6 and 8h), while mitosis and late G1 correspond to the mitotic and 12-h samples, respectively. Phase-specific values were subsequently averaged across replicates and, where applicable, across genomic categories within each class, with equal weighting. Colored circles indicate the genomic categories represented in each row, using the same color scheme as in Fig. 6A. Heatmap colors represent averaged min-max scaled CPM values. Groupings are based on visual similarities in temporal profiles (Fig. 6A) and are descriptive, without implying statistically equivalent trajectories.

Across G1, READs resolved distinct repeat-specific temporal patterns of nascent transcription, with trajectories broadly concordant between replicates (Fig. 6A,B).

Chromosome-end compartments showed a notable temporal offset. Subtelomeres displayed a relative mitotic maximum followed by an early-G1 decline and gradual recovery through mid-to-late G1, whereas telomeric signal peaked approximately 1h after mitotic exit before progressively declining, mirroring the reported early-G1 accumulation of TERRA (Porro et al., 2010). Pericentromeric repeats also showed distinct trajectories: HSat1A and other satellites (*other censat*) underwent a very early-G1 collapse followed by progressive recovery, whereas HSat1B, HSat2 and HSat3 remained low throughout G1. By contrast, gsat steadily increased throughout mid-to-late-G1, compatible with the unusually permissive and dynamic chromatin previously described at gamma-satellite arrays (J.-H. Kim et al., 2009).

Although alpha-satellite transcription and cell-cycle-dependent regulation have been previously described (Bury et al., 2020; Hoyt et al., 2022; McNulty et al., 2017), READs was able to resolve distinct temporal trajectories across active and divergent alpha-satellite compartments: asatactive started partial recovery in early-mid-G1, whereas asatdivergent exhibited a pronounced secondary rise 4h post-mitosis. Together, these profiles reveal extensive temporal heterogeneity across the linear repeatome during mitotic exit and G1, potentially reflecting distinct functional roles during cell-cycle progression.

## Discussions

Repetitive DNA has long been a blind spot of functional genomics, as conventional short read analysis pipelines routinely discard MM reads that cannot be unambiguously assigned to individual genomic loci (Cechova, 2020; Deschamps-Francoeur et al., 2020; Morrissey et al., 2024; Treangen & Salzberg, 2011). Read pileups can also be inaccurate, spurious and subjected to reference bias, particularly in highly divergent and repetitive regions (Corda et al., 2025). Here, we developed READs, an easy-to-use pipeline that makes the human repeatome measurable from short read data. To do so, we addressed the MM problem into two complementary approaches: (1) we developed and released the linear human annotation as a standalone resource, with non-overlapping annotations spanning sub/telomeres, peri/centromeres and gene-associated compartments of T2T-CHM13 (v2.0). We manually curated subtelomeric instances found at interstitial loci and telomeric ends of acrocentric *p*-arms labelled as pericentromeric satellites, to avoid misattribution of signal and misleading biological interpretations. Within this framework, a MM read remains fully informative if all its alignments fall within the same repeat category, shifting the focus from where a read maps to how many distinct annotations it overlaps. (2) On this reference, READs works as an optimized tool for normalized repeat counts. Rather than discarding MM reads, which dominate datasets such as CENPA ChIP-seq, it retains the best-scoring multiple alignments per read. Over 96% of aligned reads converge on a single label, compared with ∼41% using class-level RMSK annotations, maximizing informativeness and minimizing ambiguity. We required an aligner that reports equally best-scoring alignments at the mapping step, in both single- and paired-end modes, rather than reporting all alignments for post hoc filtering of very large files; of those we considered, only STAR and Subread-align qualified. STAR, however, left ∼64% of CENPA reads unmapped even after extensive relaxation of its search limits, with a ∼250-fold increase in runtime. By contrast, increasing Subread’s index repetitiveness threshold markedly improved mapping and MM recovery. Default k-mer frequency filtering during genome index construction, where implemented, underrepresents repeats and underestimates their signal without explicit warnings in alignment statistics, a pitfall relevant to any repeat analysis.

Most importantly, READs uncovered new biology and revised previous conclusions, revealing relationships not apparent from studies of individual repeats (Fig. 1). Centromeric transition regions closely match the nucleotide composition of alpha-satellites and subtelomeres exhibit the highest GC-richest content (∼68%) in the linear repeatome. READs also exploits sequence variants between chromosomes to build chromosome-resolvability maps: on the matched CHM13 genome, fewer than 3 in 10000 reads originating from the active alpha-satellite arrays aligned to more than one chromosome. Endogenous DSBs in quiescent RPE-1 cells concentrated at pericentromeric HSat1 arrays, with weaker HSat2 signal. The previously reported increase in DSBs at active centromeric HORs upon RAD51 depletion (Saayman et al., 2023) was not evident in our analysis. Furthermore, isogenomic mapping to the phased RPE1 genome corroborated these results showing that breaks were sharply confined to HSats1A, with no comparable enrichment in the adjacent centromeric alpha-satellites and irrespective of siRAD51 treatment. These findings refine earlier reports of endogenous centromeric fragility (Saayman et al., 2023), identifying specific pericentromeric satellite families as hotspots of spontaneous DNA breakage. Despite its pronounced DSB enrichment, HSat1A appears uncoupled from gamma-H2AX accumulation, and this finding was consistent across independent datasets (Figs. 3I; 5B,C,F). Interestingly, HSat1A also exhibited pronounced depletion of H2AX itself, suggesting that limited substrate availability may contribute to this profile. HSat1A is a major component of pericentromeric constitutive heterochromatin - an environment described as refractory to gamma-H2AX (Altemose, Logsdon, et al., 2022; Cowell et al., 2007; J.-A. Kim et al., 2007) and characterized by restricted H2AX incorporation (Seo et al., 2014). Yet, notably, HSat1B, the other DSB-prone satellite within the same environment, showed early and persistent gamma-H2AX enrichment after irradiation. This divergence was also apparent in unirradiated quiescent fibroblasts, raising the possibility that gamma-H2AX profiling may underestimate DNA breaks at specific satellites. Earlier studies described a broad temporal shift of gamma-H2AX from euchromatin to heterochromatin (Natale et al., 2017), READs instead reveals an additional layer of complexity, showing that DDR kinetics are stratified by repeat identity rather than by chromatin state alone. Thus, collapsing repeats into a generic label, as done thus far, is not merely an oversimplification, but can represent a source of biological misinterpretation.

More broadly, READs reveals repeat-level interactions that earlier studies often failed to resolve or report. Their analytical frameworks, which discarded or filtered out MM reads (Dellino et al., 2019; Fumagalli et al., 2012; Marzec et al., 2015; Natale et al., 2017; Popay et al., 2026; Stefanova et al., 2023) or retained a single alignment among equally optimal mappings (Canela et al., 2019; Saayman et al., 2023), often using pre-T2T incomplete references (Canela et al., 2019; Dellino et al., 2019; Fumagalli et al., 2012; Marzec et al., 2015; Natale et al., 2017; Popay et al., 2026; Seo et al., 2012; Stefanova et al., 2023), were not designed to detect them. Outside telomeres, NR2C/F and TRF2 binding sites were reported to overlap predominantly in ALT+ cells, based on uniquely mapping reads and after excluding repeat-overlapping peaks (Marzec et al., 2015). By extending the analysis to repetitive compartments, READs revealed their co-enrichment, with HMBOX1, across peri/centromeric satellites, preferentially in ALT- cells, with HSat1A emerging as the strongest NR2C/F hotspot. In senescent irradiated fibroblasts, READs recapitulated preferential gamma-H2AX enrichment at telomeres over centromeres (Fumagalli et al., 2012), while revealing the involvement of pericentromeric satellites. READs additionally expanded Fumagalli’s et al., (2012) study by resolving the repeat-specific gamma-H2AX landscape in non-irradiated quiescent cells, uncovering even more pronounced enrichment at telomeric repeats, a feature not apparent from their megabase-scale ChIP-seq analysis of chromosome ends. READs also extended JQ1-induced BRD4 occupancy to pericentromeric HSat1B (Corless et al., 2023) and TEAD4 binding to the centromeric core (Franklin et al., 2025; Wang et al., 2026). Consistent with previous repeat-aware mapping approaches (Deng et al., 2012; Stong et al., 2014), READs recovered pronounced subtelomeric CTCF enrichment, with haplotype-resolved analyses localizing the strongest signal to chr20*p*. READs thus recapitulates known biology, refines previous conclusions and reveals findings inaccessible to the pre-T2T era.

The unexpected CENPA enrichment at gamma-satellites may reflect non-canonical deposition outside active alpha-satellite arrays. Gamma-satellites are GC-rich tandem arrays of divergent ∼220-bp monomers that can adopt a transcriptionally permissive chromatin state (Altemose, Logsdon, et al., 2022; J.-H. Kim et al., 2009). CENPA was profiled by native ChIP after MNase digestion, without crosslinking (Logsdon et al., 2021), so the signal more likely reflects genuine nucleosome occupancy rather than co-recovery by spatial proximity. Neighboring monomeric alpha-satellites did not exhibit the same enrichment pattern, weighing against continuous histone spreading. CENPA is transiently deposited at ectopic, transcriptionally active sites in early G1 (Nechemia-Arbely et al., 2019). In gamma-satellites, READs revealed a progressive increase in nascent transcriptional signal from 2h post-mitotic exit in early G1 through to late G1 and an early gamma-H2AX response post-IR, along strong H2AX accumulation, suggesting an accessible and dynamic chromatin environment that may favor ectopic CENPA incorporation. Enrichment was also stronger at gamma-satellite blocks located closer to active arrays, pointing to a role for the local centromeric context. A modest, model-dependent excess of cis contacts cautiously supports this (Marina Popova, personal communication).

The cell-cycle analysis of nascent transcription revealed repeat-specific temporal signatures. Mitotic peaks across all peri/centromeric and subtelomeric categories potentially reflect the relative persistence of repeat transcription during global mitotic repression, although their broad occurrence precludes the inference of repeat-specific mitotic functions from these profiles alone. The most informative distinction emerged after mitotic exit, when repeats resolved into distinct early-, mid- and late-G1 trajectories. These ranged from the telomeric peak ∼1 h after mitosis, consistent with the reported early-G1 TERRA accumulation (Porro et al., 2010), to the transcriptional recovery of HSat1A but not HSat1B. Extending previous alpha-satellite profiles (Hoyt et al., 2022), these dynamics suggest that repetitive compartments are subject to distinct transcriptional regulation during cell-cycle re-entry.

Our analyses transform public NCBI GEO datasets into new biological discoveries within the human repeatome. READs enables profiling of virtually all reads in our sequencing and omics data, maximizing the recovery of repeat-associated signals. Yet, it also calls for high-quality dataset availability and improvements in experimental design to be able to have reliable normalization. This is especially important considering our evidence that the representation of the human repeatome changes dramatically across ChIP-seq input control samples, despite their intended role in representing genomic background, not only between different cell lines but also between independent experiments performed in the same cell line. Here, we tried as much as possible to select datasets with case-matched controls and sufficiently detailed metadata, yet the scarcity of suitably designed experiments meant that several lacked biological replication. These practical limitations motivated the READs requirements and recommendations (Supplementary Fig. 5), and new associations warrant validation in independent experiments. Where matched assemblies exist, isogenomic mapping adds locus- and haplotype-level resolution; importantly, in RPE1, the two approaches were closely concordant. As T2T assemblies of experimentally relevant cell lines become available (Pačar et al., 2026; Volpe et al., 2025), “matched’ linear repeatomes will be rebuilt for each to expand READs’ use. The T2T-CHM13 (v2.0) implementation is therefore not a fixed reference, but the first instance of a scalable framework. This study establishes the repeatome as a biologically interpretable component of the human genome that, through READs, can now be systematically measured in short reads sequencing data at scale.

## Materials and Methods

### Retrieval of sequencing data

Raw human enrichment-based sequencing datasets were downloaded from NCBI Gene Expression Omnibus (Edgar et al., 2002) using the SRA Toolkit (v3.0.1). The selection focused on short read sequencing assays whose signal quantification was expected to be informative in the context of repetitive genomic regions. Datasets were selected either based on prior knowledge of repeat-associated enrichment patterns or to explore new potential repeat involvement. Because downstream analyses rely on normalization against control samples, only datasets for which appropriate control experiments (e.g. input DNA) were available were retained. A complete overview of all datasets used in this study, including accession numbers, source publication, treatment, number of biological replicates, assay type, sequencing layout, cell line, year of publication, summary alignment and duplicate removal statistics, is provided in Supplementary Table 3. Biological replicates correspond to distinct samples, as defined in the original studies.

### Construction, curation and characterization of the linear repeatome

A linear, genome-wide, non-overlapping annotation for the T2T-CHM13 (v2.0) was constructed as the foundational reference for all enrichment analyses performed in this study, unless stated differently. The annotation was generated by integrating sub/telomeric, peri/centromeric, rDNA and gene-associated regions from publicly available resources.

The RMSK (v4.1.2-p1) (https://github.com/Dfam-consortium/RepeatMasker) annotations for the T2T-CHM13 (v2.0) reference genome include entries classified as “TAR1#Satellite/subtelo”. These annotations were extracted using a custom R script and converted into BED format. Annotation tracks were loaded and inspected using IGV (v2.15.2) (Robinson et al., 2011). Telomeric regions were obtained from the T2T-CHM13 (v2.0) telomere annotation (https://github.com/marbl/CHM13) (Nurk et al., 2022), retaining only distal telomeric sequences and excluding interstitial instances where present.

The T2T-CHM13 (v2.0) centromeric and pericentromeric regions were derived from the CenSat annotation (https://github.com/kmiga/alphaAnnotation) (Altemose, Logsdon, et al., 2022) downloaded from the UCSC Genome Browser (Casper et al., 2026). This resource defines centromeric transition regions and eleven satellite categories across satellite-rich peri/centromeric domains and their 5-Mb flanking regions and includes rDNA arrays on acrocentric chromosomes. For the Y chromosome, satellite array annotations span the entire chromosome.

The remaining portion of the genome, defined as the interval between pericentromeric and subtelomeric regions, was divided into four functional categories: transcription start sites ±3 kb (TSS), transcription end sites ±3 kb (TES), gene bodies, and intergenic regions. To this end, we used the gene models included in the chm13v2.0_RefSeq_Liftoff_v5.2.gff3 annotation files retrieved from the https://github.com/marbl/CHM13 repository, which were previously generated by lifting the RefSeq transcript coordinates (Goldfarb et al., 2025) with Liftoff (v5.2) (https://github.com/agshumate/Liftoff) (Shumate & Salzberg, 2021). TSS and TES coordinates were defined for each transcript, accounting for strand orientation. Regions were assigned according to a hierarchical priority (TSS > TES > gene body > intergenic), removing overlaps to generate mutually exclusive categories. Overlapping intervals within each category were subsequently merged. The four annotation types occupy the following proportions of the “rest” category: TES (0.075041), TSS (0.101546), gene bodies (0.449814), and intergenic regions (0.373690). Annotation tracks were loaded and inspected using IGV (v.2.15.2).

The publicly available annotations were curated and merged into a single genome-wide linear reference. Overlapping features from various sources were manually evaluated and selectively incorporated to maximize genomic coverage while enforcing mutual exclusivity between categories. This curation step ensured that each genomic position was assigned to a single label, enabling unambiguous downstream enrichment analyses.

All internal “TAR1#Satellite_Subtelo” intervals were removed (Supplementary Fig. 2B), and the remaining annotations were retained only if directly contiguous with distal telomeric regions, as expected for genuine subtelomeric sequences. Moreover, because telomeric and subtelomeric annotations partially overlap, due to shared telomere-associated repeat (TAR) motifs, manual linearization was performed to enforce a strictly non-overlapping reference. Telomeric coordinates were retained as fixed anchors, and subtelomeric intervals were adjusted to begin immediately downstream (Supplementary Fig. 2C). The curated subtelomeric annotations were saved as a new BED file and used for all downstream analyses involving subtelomeric regions. Annotation tracks were loaded and inspected using IGV (v2.15.2).

The CenSat reference defines peri/centromeric regions encompassing satellite-rich domains and 5 Mb of flanking sequence on the *p* and *q*-arms (Altemose, Logsdon, et al., 2022). Therefore, the short arms of acrocentric chromosomes are included in their entirety within this annotation, resulting in the erroneous assignment of their distal termini to the pericentromeric “CenSat” category (Supplementary Fig. 3). Moreover, subtelomeric annotations are absent from the source data for several chromosome arms (Supplementary Fig. 3A). Consequently, the distal “CenSat” intervals were manually reassigned to “telomere” based on overlap with the validated telomeric annotation used in this study (Supplementary Fig. 3B-F), with telomeric coordinate*s* arbitrarily prioritized in cases of imperfect overlap (Supplementary Fig. 3B,C). Subtelomeric annotations were incorporated at all chromosome ends where supported by the source data (Supplementary Fig. 3D).

For each repeat of the linear repeatome, six pairwise nucleotide-content measures (C+A, G+A, C+G, C+T, T+G and T+A) were calculated by summing the counts of the corresponding nucleotides, dividing by the total sequence length and multiplying by 100. Plots were produced with ggplot2 (v3.5.2) R package (Wickham, 2016).

### Sequencing reads pre-processing

Raw sequencing reads were initially assessed for overall quality and adapter contamination using FastQC (v0.11.9) (https://github.com/s-andrews/FastQC) (Andrews, 2010). Among the selected datasets (Supplementary Table 3), PRJNA559484, GSE32465, PRJNA885500 and GSE25577 showed evidence of Illumina Universal Adapter contamination. Adapter trimming was therefore applied selectively to the affected datasets using Trimmomatic (v0.39) (https://github.com/usadellab/Trimmomatic) (Bolger et al., 2014). Trimming was performed using the TruSeq3 adapter reference, with removal of low-quality bases from both read ends (LEADING:3 TRAILING:3), sliding window size of 4 bases and minimum average Phred score of 15 (SLIDINGWINDOW:4:15), and exclusion of reads shorter than 50 bp after trimming (MINLEN:50). Illumina Small RNA 3’ Adapter was instead detected in GSE179576 dataset and trimmed from each sample using cutadapt (v5.1) (https://github.com/marcelm/cutadapt) (Martin, 2011) with parameters -q 20 -trim-n -O 5 -m 20.

### General overview of the READs pipeline

Repeat Enrichment Analysis of sequencing Dataset (READs) is a multi-step computational pipeline developed in this study to quantify and visualize the enrichment of short read sequencing data across the human repeatome. The workflow is designed to integrate read mapping information with a linear, non-overlapping repeatome annotation and to summarize enrichment patterns through quantitative metrics and heatmap-based visualizations. The READs pipeline is composed of two main phases. The first phase (pre-READs) relies on standard bioinformatics tools for data alignment to the T2T-CHM13 (v2.0) reference genome and post-processing. The second phase (READs) consists of a custom R-implementation developed in this study, which performs repeat-aware read assignment, normalization, and enrichment quantification at the genome-wide, chromosome, and RMSK transposable-element levels; however, the latter was not performed on the datasets presented in this study and therefore not described here. To manage data across samples, the R implementation defines two custom S4 classes: each processed sample is encapsulated in a (1)seqExperiment object, which stores the mono-annotation counts, bi-annotation counts, repeat-level read collections, and optionally chromosome-level and RMSK-derived mapping statistics. Collections of samples, together with their associated metadata, are managed as (2)seqExperimentList objects, which make it easy to access, filter, and analyze multiple samples together. Sample grouping is defined using metadata annotations, with each sample assigned to a condition through a designated grouping column. Additional covariates encoded in the sample metadata, such as cell type, may optionally be included to enable adjusted group comparisons.

### Read mapping within the READs pipeline

The T2T-CHM13 (v2.0) haploid human genome was downloaded from the UCSC Genome Browser in FASTA sequence format and has been used as the primary reference for read alignment (Supplementary Table 3) across all datasets, unless otherwise specified.

Because reported MM locations are not necessarily restricted to optimal alignments across aligners and reporting modes, we evaluated STAR (v2.7.11b; https://github.com/alexdobin/STAR) and the Subread-align tool from the Subread (v2.0.6) package (https://github.com/ShiLab-Bioinformatics/subread), against a CENPA ChIP-seq dataset and matched input sample (PRJNA559484). Both aligners can be configured to restrict the reporting of MM locations to equally optimal alignments according to their respective alignment criteria, without requiring additional user-defined minimum alignment-score thresholds or maximum mismatch/indel limits.

Subread’s build-index tool filters high-frequency k-mers to reduce the representation of highly repetitive genomic regions; by default, 16-mers occurring more than 100 times in the reference genome are excluded from the index. We therefore increased and kept the filtering threshold to 5000 (-f 5000). Subread-align was run in genomic DNA mode (-t 1) with MM enabled (--multiMapping) and up to 50 equally best mapping locations reported per read (-B 50).

STAR was run in genomic DNA configuration (--alignEndsType EndToEnd, --alignIntronMax 1) and restricted to alignments with the best alignment score (--outFilterMultimapScoreRange 0), with up to 50 alignments written per MM read (--outSAMmultNmax 50) and their order randomized (--outMultimapperOrder Random). To accommodate the extreme repetitiveness of centromeric CENPA reads, STAR was evaluated with progressively relaxed MM and seed/window search limits (https://github.com/alexdobin/STAR/issues/506). The initial configuration allowed up to 5000 MM loci (--winAnchorMultimapNmax 5000, --outFilterMultimapNmax 5000). In a second configuration, these limits were increased to 10000, and the internal seed- and window-search limits were expanded (--alignWindowsPerReadNmax 30000, --alignTranscriptsPerReadNmax 30000, --alignTranscriptsPerWindowNmax 300, --seedPerReadNmax 3000, --seedPerWindowNmax 300, --seedNoneLociPerWindow 1000). A final configuration additionally increased the maximum seed multiplicity (--seedMultimapNmax 50000) and associated MM/search limits to test whether ultra-repetitive seeds remained the principal constraint on CENPA alignment.

Based on the benchmark mapping performance on PRJNA559484 (Supplementary Table 4), the Subread aligner was selected as the mapping tool operating in the pre-READs step of the READs pipeline.

### Alignment data import within the READs pipeline

To reduce computational load and memory consumption associated with processing BAM files directly in R, alignment files are converted from BAM to BED format during the pre-READs step using custom Bash scripts relying on SAMtools (Li et al., 2009). The conversion was applied to all datasets analysed in this study (Supplementary Table 3). For single-end data, the script removes unmapped reads and records the start and end coordinates of each alignment. For paired-end data, it reports the leftmost and rightmost genomic coordinates of each properly mapped read pair. Within READs, BED files are imported directly into R as GRanges objects using the import() function from the rtracklayer package (v1.62.0) (Lawrence et al., 2009). The score field is discarded, while read identifiers are retrieved from the BED name column and stored as the names of the resulting GRanges objects.

### Removal of PCR duplicates within READs

The optional deduplication step [findDedupIDs()] is applied as a custom procedure within the READs R implementation. It is designed to identify and collapse redundant alignments that may arise from PCR amplification, thereby reducing potential overcounting of reads mapping to identical genomic coordinates while preserving the underlying MM structure of the data. This deduplication procedure was applied to all datasets analysed in this study (Supplementary Table 3). For each read identifier, the total number of alignments across the entire sample is first computed. Reads are then grouped by genomic coordinates, defined as alignments sharing the same chromosome, start position, end position, and strand (Supplementary Fig. 6A). When multiple reads map to the same coordinate group, a single representative read is retained, and all the other read alignments within that group are blacklisted and removed (Supplementary Fig. 6B,C). The representative is selected as the read with the highest total number of alignments across the entire sample, maximizing the retention of distinct mapping positions while preventing redundant counting of reads produced from the same genomic fragment. In cases where multiple reads share identical mapping multiplicity, the tiebreak is resolved by lexicographic ordering of read identifiers (Supplementary Fig. 6D). Blacklisting is applied independently within each coordinate group: only the alignment(s) discarded at that specific coordinate are removed, without propagating removal to other alignments of the same read located elsewhere in the genome.

To benchmark the coordinate-based deduplication strategy implemented in READs against a standard duplicate removal approach, we used Picard MarkDuplicates (v2.25.1) (https://github.com/broadinstitute/picard) with default parameters to a subset of the analysed datasets (Supplementary Table 5). These results were used exclusively for benchmarking purposes and were not employed in downstream analyses.

### Read Assignment, Quantification and Normalization within READs

Reads (referring hereafter to both single reads and read pairs) are assigned to a given annotation if at least one of their alignments overlaps an annotation of that type by at least 50% of the alignment length (Fig. 3A). A read is therefore considered unannotated only if none of its alignments meets the overlap criterion for any annotation type. Since the criterion is evaluated independently for each alignment and annotation type, a read may be assigned to multiple annotation types through different genomic alignments. Read-level genomic coordinates are preserved throughout the analysis.

Read-annotation type relationships are encoded in a read × annotation type matrix. Rows correspond to unique read identifiers, while columns represent linear repeatome annotations together with the four gene-associated categories (TSS, TES, gene body, intergenic). Following construction of this matrix, reads are classified according to the number of distinct linear annotations to which they are validly assigned (Fig. 3A). Reads assigned to exactly one annotation type are classified as mono-annotation and used for enrichment quantification. Among these, reads assigned to repeat annotations specifically, excluding the gene associated categories, are additionally used for all downstream chromosome-level analyses. This classification reframes the MM problem in the context of repeat enrichment analysis: rather than filtering reads with multiple genomic alignments, the workflow asks whether those alignments converge on a single label. When they do, the read is fully informative regardless of its mapping multiplicity. Reads assigned to exactly two annotations are classified as bi-annotation and retained for bi-annotation enrichment analyses. Prior to bi-annotation read extraction, TSS, TES, gene bodies, and intergenic regions are collapsed into a single “rest” category. This collapsing is applied exclusively within the bi-annotation context, so that any read bridging one repeat annotation and any of the four gene-associated annotations contributes a single count to the corresponding repeat–“rest” pair. The results presented in this work focus exclusively on mono-annotation counts (Fig. 3B).

For each sample, mono-annotation reads are quantified by counting reads uniquely assigned to each annotation type (either a repeat type or one of the four gene-associated categories). To account for differences in sequencing depth, raw counts are normalized to counts per million (CPM) by dividing each count by the total number of mono-annotation reads across all categories in that sample, and scaling by one million.

### Chromosome-level Mapping Analysis within READs

For each repeat, mono-annotation reads are grouped by their chromosome of alignment and per-chromosome counts are computed. Read identifiers are evaluated across chromosomes to distinguish reads mapping exclusively to a single chromosome ("unique reads") from reads mapping to two or more chromosomes ("shared reads"). Among shared reads, those mapping to exactly two chromosomes are additionally resolved into pairwise chromosome combinations; reads shared across more than two chromosomes contribute to the overall shared-read counts but are not resolved into a specific chromosome group (Fig. 2C).

Enrichment quantification at the chromosome level relies on unique per-chromosome counts; pairwise chromosome bimapping counts can optionally be incorporated, although they have not been included in the current study. Normalization uses a global library size strategy: counts are divided by the total number of mono-annotation reads across all categories in the sample and scaled by one million. This global denominator, rather than a repeat-specific total, keeps chromosome-level CPM values comparable across repeats with very different absolute abundances.

A chromosome × chromosome sharing matrix was generated from mono-annotation asatactive reads in the CHM13 WGS sample (SRR10393062). For each chromosome, diagonal entries report the total number of distinct reads with at least one alignment on that chromosome, including reads mapping exclusively to that chromosome and reads also mapping elsewhere (unique + shared). Off-diagonal entries report the number of distinct reads shared between each chromosome pair. Reads aligning to more than two chromosomes contributed to every corresponding pair. Chromosomes with no shared reads with any other chromosome were excluded before clustering.

For clustering, raw shared-read counts ((s)) were converted to pairwise distances as d = 1 − (s / max(s)), where ( / max(s)) is the largest off-diagonal shared-read count. Thus, chromosome pairs sharing more reads have smaller distances. Hierarchical clustering was performed using complete linkage.

To characterize chromosome-level alpha-satellite specificity, an auxiliary descriptive analysis was performed on the per-chromosome “unique” and “shared” read counts generated by READs for the CHM13 WGS sample (SRR10393062). Resolvability was calculated separately for each chromosome and alpha-satellite class (asatactive, asatinactive, asatdivergent and asatmon) as the percentage of “unique” reads relative to all mono-annotation reads of the same alpha-satellite class aligned to that chromosome (“unique” + “shared”). Resolvability profiles were visualized as dot plots using ggplot2 (v3.5.2).

### Pairwise sample comparison implemented in READs

The enrichment or depletion of read signal in one sample with respect to another (e.g. a control sample) is measured across all the annotation types using log2FC of normalized read counts. Categories are retained only if at least one sample has more than 4 reads. For each retained category, log2FC is computed as log2((CPM_test + 1) / (CPM_ref + 1)), where a pseudo count of 1 is added to both terms prior to division to stabilize estimates for low-count categories and avoid undefined values. Log2FC-based comparisons are applied consistently across whole genome-level and chromosome-level analyses.

For each retained category, statistical significance of enrichment/depletion is assessed using a chi-square test applied to a 2×2 contingency table constructed from raw counts, contrasting reads mapping to that category against all remaining reads in the sample. For genome-level and chromosome-level comparisons, asymptotic chi-square p-values are computed with Yates’ continuity correction, testing for departures in either direction (enrichment or depletion). In all cases, resulting p-values are adjusted for multiple testing using the Benjamini-Hochberg procedure. A category is annotated as significantly enriched/depleted in downstream visualizations when the p-value (or adjusted p-value by default) falls below a significance threshold (default 0.05) and the absolute log2FC exceeds an effect-size cutoff (default 0.58). Both thresholds are user-adjustable and are applied at the visualization stage rather than as a filter on the underlying comparison results.

### Between-group comparison implemented in READs

Group-level differential enrichment analysis compares groups of samples where biological replication is available in at least one group included in the linear model. Depending on the original experimental design, individual conditions may comprise a single sample. This analysis is available only for canonical genome-wide analyses and is not supported for chromosome-level analyses.

Differential enrichment analysis between groups of samples is performed using the limma R package (Ritchie et al., 2015), in combination with the voom transformation (Law et al., 2014). Raw counts are transformed using voom, which converts count data into log2 counts per million (logCPM) and estimates observation-level precision weights based on the mean–variance relationship. A linear model is then fitted to the transformed data using the lmFit() function, with sample groups specified through the corresponding metadata column. For each annotation category, individual samples constitute the observational units of the linear model. An optional covariate can also be included in the design matrix to account for additional sources of variation.

Differential enrichment is assessed by defining a contrast between two conditions, hereafter referred to as the test and reference conditions. When multiple comparisons are requested, each contrast is evaluated separately using contrasts.fit(), followed by empirical Bayes moderation of the standard errors with eBayes() and two-sided moderated t-tests. When control conditions are additionally specified, a ratio-of-ratios contrast is performed by comparing the difference between the test and its corresponding control against the difference between the reference and its corresponding control. This approach allows differences between the test and reference conditions to be assessed while accounting for the respective control signals.

For each comparison, results are extracted using the topTable() function and include log2FC, nominal p-values and Benjamini–Hochberg-adjusted p-values. Positive log2 fold changes indicate higher enrichment in the test condition relative to the reference condition. The limma version used in this study is 3.66.0.

In this study, group-level differential enrichment analysis was applied to PRJNA559484 and GSE60526. For PRJNA559484, two CENPA ChIP-seq samples were compared against two corresponding input samples in an unpaired linear model. For GSE60526, a single linear model was fitted across 15 samples distributed among 13 groups, with 12 condition-specific contrasts defined against a common input sample (Supplementary Table 3). No additional covariates, replicate-blocking factors or ratio-of-ratios contrasts were used.

### Heatmap generation in READs

Results of pairwise and group-level comparisons are visualized using heatmaps generated with the ComplexHeatmap R package (v2.26.1) (Gu et al., 2016). By default, heatmaps display log2FC values, with a diverging color scale centered at zero to highlight relative enrichment and depletion. For pairwise comparisons, log2FC values are calculated as log2((CPM_test + 1) / (CPM_ref + 1)), whereas group-level comparisons display the logFC estimated by limma using voom-transformed logCPM values. The default color scale ranges from −3 to +3, with values outside this range saturated at the corresponding limits. Regions lacking valid measurements in a given comparison are displayed as missing values and rendered in grey. Statistical significance, determined using a user-defined p-value threshold (default: 0.05) and a minimum absolute log2FC threshold (default: 0.58), is overlaid directly onto heatmap cells using asterisks. Adjusted p-values are used by default, although nominal p-values can also be selected. Alternatively, heatmaps can display log2-transformed CPM values scaled across samples separately for each category. For pairwise comparisons involving exactly two samples, mean-centering is applied instead of z-score scaling. Finally, when displaying log2FC values, heatmap rows representing sample contrasts can optionally be split into user-defined groups using the contrastSplit parameter.

### Cell Cycle PRO-seq Analysis

The Drosophila melanogaster reference genome (dm6) was downloaded from the UCSC Genome Browser and combined with T2T-CHM13 (v2.0) to generate a joint reference. Joint-genome indexing and alignment of GSE179576 reads (Hoyt et al., 2022) were performed using buildindex and subread-align from the Subread package, respectively, with the parameters described above. Drosophila-aligned reads were subsequently removed, and all downstream analyses were performed on human-aligned reads only.

Unlike other datasets analysed with READs, GSE179576 lacked suitable matched control for calculating enrichment. The asynchronous samples (SRR15052413/4) were not used as a reference because their population is predominantly in G1 (Hoyt et al., 2022), which would introduce a cell-cycle-phase bias. READs was therefore applied in a descriptive mode in which mono-annotation counts for each category were normalized to CPM by dividing by the total number of mono-annotated reads in the corresponding sample and scaling by one million. Because CPM corrects for library size but not annotation length, values were used to assess temporal changes within individual categories rather than absolute differences between repeat classes. In the absence of a case-control comparison, log2 fold-change calculations and χ²-based significance testing were not performed. CPM profiles across cell-cycle timepoints were plotted for both replicates using ggplot2 (v3.5.2).

To then summarize such temporal changes specifically during mitotic exit and G1 progression, we excluded the asynchronous samples and focused on the CPM profiles of the 19 genomic categories. For each category and replicate, observed CPM values were independently min-max scaled to 0-3 across mitosis and the post-mitotic time points. This transformation preserves the relative temporal ordering of CPM values within each category and replicate while removing differences in signal abundance and scaling the observed range of variation to a common interval. Scaled values were averaged with equal weight across sampled time points within early G1 (1, 1.5, 2, 3 and 4 h) and mid G1 (6 and 8 h), while mitosis and late G1 were represented by the mitotic and 12-h samples, respectively. Phase-specific values were then averaged with equal weight across replicates. Based on visual inspection of the original replicate-resolved temporal profiles previously described, genomic categories were qualitatively assigned to three two-category groups and 13 individual categories. For the grouped categories, normalized phase-specific values were averaged with equal weight across the constituent categories. No automated clustering or statistical similarity threshold was applied. The resulting heatmap summarizes relative temporal patterns rather than differences in absolute signal abundance or the magnitude of temporal variation across genomic categories.

### Haplotype-aware Isogenomic Analysis

A diploid genome derived from the RPE-1 cell line (Volpe et al., 2025) (https://github.com/GiuntaLab/RPE1) was previously assembled within the Giunta Laboratory of Genome Evolution. The RPE1 (v1.1) diploid genome was used exclusively for the alignment of PRJNA885500 (Saayman et al., 2023) and GSE277720 (Popay et al., 2026) datasets.

Repeat annotations for the diploid RPE1 genome were previously obtained using RMSK. Subtelomeric annotations were derived by filtering the RMSK BED file for entries annotated as “#TAR1”. This filtering step produced annotations corresponding to both internal and distal #TAR1 instances. Distal #TAR1 elements were subsequently manually identified based on their genomic position relative to chromosome ends and were readily distinguishable using IGV (v2.15.2). Annotations of centromeric alpha-satellite repeats were obtained from the RPE1 diploid genome assembly (Volpe et al., 2025). Classical human satellites 1A and 1B were also derived, filtering the RMSK BED file for entries annotated as “SAR” and “HSATI”, respectively. Classical human satellites 2 and 3 were annotated by using a custom script developed by Nicolas Altemose (https://github.com/altemose/chm13_hsat). PRJNA885500 and GSE277720 sequencing datasets were mapped against the diploid RPE1 (v1.1) genome, using Bowtie2 (v2.5.4) (https://github.com/BenLangmead/bowtie2) (Langmead & Salzberg, 2012) with the following parameters: --end-to-end --sensitive --no-mixed (only GSE277720) --no-discordant (only GSE277720) --no-unal. Filtered alignment files for GSE277720 were produced using samtools view -q 20, retaining only reads with a MAPQ greater than 20, corresponding to a probability of incorrect alignment below 1%.

Both for the unfiltered and the filtered alignment files of GSE277720, MACS3 (v3.0.2) (Doherty et al., 2026) (https://github.com/macs3-project/MACS) callpeak module was used to call narrow peaks by comparing the immunoprecipitated sample (CTCF) against its corresponding input control sample, using the parameters: -f BAMPE -B -g 6.00e9 -q 0.01. Filtered and unfiltered treatment pileup and control lambda bedGraph (BDG) files generated by callpeak were loaded and overlaid in IGV (v2.15.2). Signal enrichment was assessed by visually identifying regions exhibiting increased signal in the immunoprecipitated condition. The resulting narrow peaks (narrowPeak files) were used to identify regions of statistically significant enrichment (q < 0.01). Distal #TAR1 enrichment was determined by assessing the co-localization of narrow peak filtered and unfiltered summits with distal #TAR1 annotations, derived and identified as described above. Summits overlapping distal #TAR1 elements were interpreted as evidence of subtelomeric enrichment and visualized in a chromosome-wide, haplotype-resolved genomic view, using ggplot2 (v3.5.2). An additional chromosome-haplotype view was generated after explicitly excluding exclusively summits overlapping distal #TAR1 elements, providing an overview of genome-wide enrichment patterns.

For the alignment files of PRJNA885500, MACS3 (v3.1.0) callpeak module was used to call broad peaks by comparing each END-seq sample (siCTRL and siRAD51) against its corresponding input control sample, using the parameters: --broad -g 3.0e9 -q 0.01 --broad-cutoff 0.01 -B. The resulting broad peaks (broadPeak files) were used to identify regions of statistically significant enrichment (q < 0.01), shown as grey shading. To obtain fold-enrichment signal tracks, the treatment pileup and control lambda bedGraph files generated by callpeak were compared using the MACS3 bdgcmp module (-m FE). Fold-enrichment tracks, broad peaks, and annotations of selected repetitive regions were visualized using the R/Bioconductor package karyoploteR (v1.28.0) (Gel & Serra, 2017).

## Data Availability

All sequencing datasets analysed in this study are publicly available through the NCBI Gene Expression Omnibus (GEO) and Sequence Read Archive (SRA), with accession numbers and associated metadata provided in Supplementary Table 3.

## Code Availability

The READs pipeline is available on GitHub (https://github.com/GiuntaLab/READs). Owing to file size limitations, the genomic resources required to run READs, together with example input and output files demonstrating the application of the pipeline, are available through Zenodo (https://doi.org/10.5281/zenodo.24831325).

## Acknowledgements

Computational analyses were performed using institutional resources at the Department of Biology and Biotechnology “Charles Darwin”, Sapienza University of Rome. We thank Magdalena Arnal Segura for her early contributions, which helped lay the computational groundwork for the READs project, and all members of the Giunta Lab for their support and discussions throughout its development. We are particularly grateful to Mauricio Daniel Orantes Bonilla for his critical reading of the manuscript and valuable scientific feedback. We thank Aaron Straight and Jennifer Gerton, and members of their labs, for insightful discussions and Marina Popova for generously sharing unpublished observations. We also thank our collaborators Paola Vagnarelli and Denise Ragusa (Brunel University), Viviana Risca (Rockefeller University), the Skoultchi Lab (Albert Einstein College of Medicine), Stefano Cacchione and Erica Salvati (Sapienza University of Rome), Lovorka Stojic and Giulia Guiducci (Barts Cancer Institute), Catherine Naughton (University of Edinburgh), and Yael Nechemia-Arbely and Angela Enriquez (University of Pittsburgh) for sharing insights and their early interest in testing READs for their datasets.

## Author Information

S.G. conceived the study. V.M., A.C. and S.G. developed the methodological strategies to address multimapping and multiannotation, including the read-assignment and annotation-overlap logic. V.M. constructed, manually curated and characterized the linear human repeatome, with A.C. constructing the gene-associated compartments and defining their annotation hierarchy. V.M. and A.C. designed and developed the READs pipeline. V.M. developed preliminary computational implementations, and A.C. consolidated them into a unified workflow. V.M. and A.C. optimized the multimapping alignment parameters, investigated genome-index repetitiveness thresholds and evaluated mapping efficiency and computational performance. V.M. benchmarked and validated READs, selected, curated and processed the publicly available sequencing datasets, and performed the READs-based genomic, chromatin, DNA damage and nascent transcription analyses. L.C. contributed to the early computational development of the project and performed the haplotype-aware isogenomic analyses. L.C. established the GitHub repository. E.B. contributed to the initial development of the project and interpretation of the results. V.M. and S.G. led the biological interpretation of the results and V.M. prepared the figures and supplementary materials, with contributions from L.C. to isogenomic visualization. A.C. supervised the computational aspects of the study. S.G. supervised the study throughout and acquired funding. V.M and S.G. wrote the original draft of the manuscript. All authors contributed to manuscript revision and approved the final manuscript.

---

**Supplementary Fig. 1.**
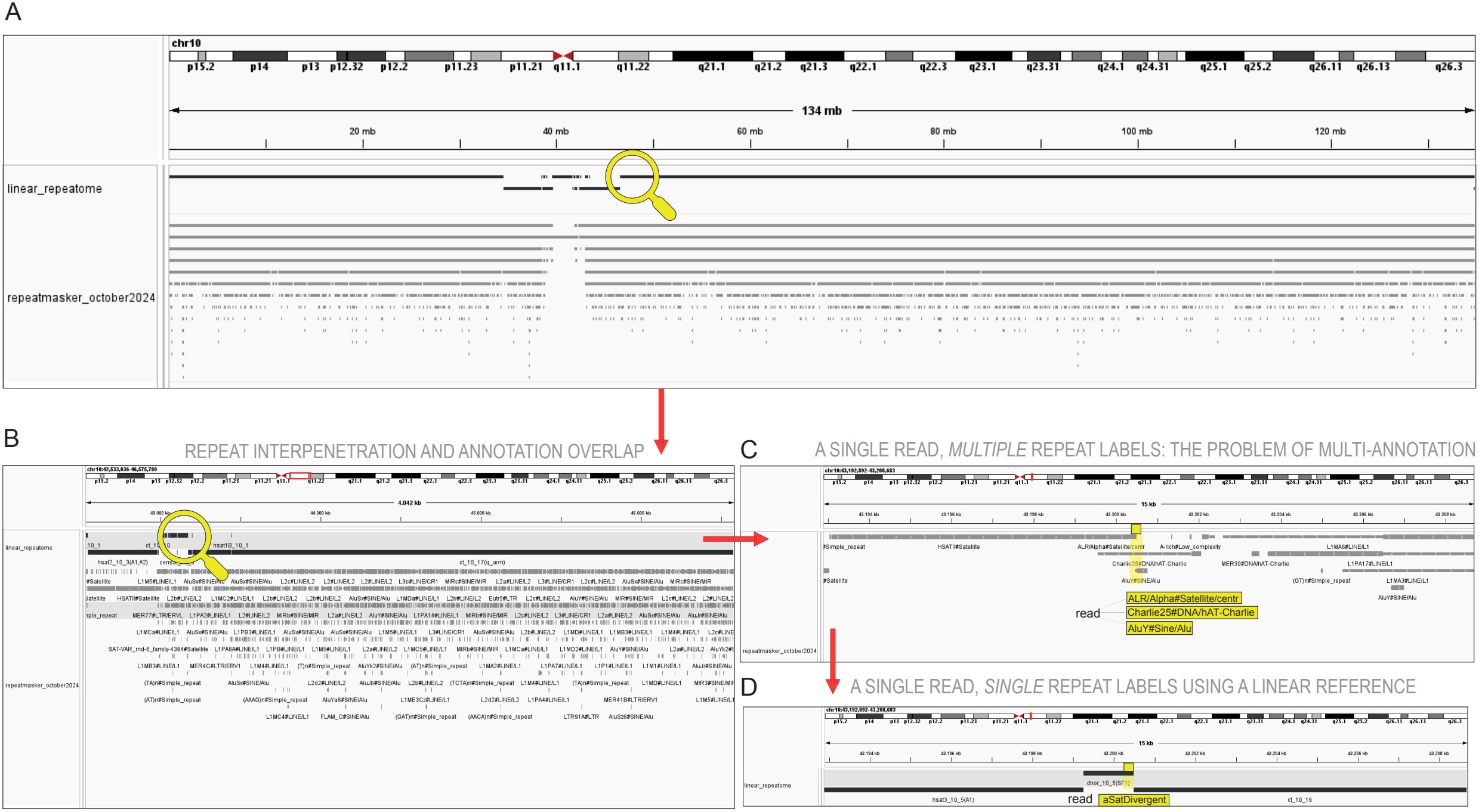
Overlapping RMSK annotations cause locus-level multiannotation, resolved by the linear repeatome. **A**, Genome browser view of chromosome 10 comparing a densely stratified landscape of overlapping repeat annotations (RMSK) against a single linear track (linear annotation). **B,** Zoomed view of the region indicated in A, showing nested annotations across multiple repeat tracks at the same locus, contrasted with the corresponding single interval in the linear annotation reference. **C,** Further zoomed view of a cartoon sequencing read simultaneously overlapping three independently annotated RMSK elements at the same genomic locus, illustrating the repeat-read assignment ambiguity. **D,** Same cartoon sequencing read and locus as in C, shown against the linear annotation reference, resolving to a single non-overlapping annotation and enabling unambiguous read assignment.

**Supplementary Fig. 2.**
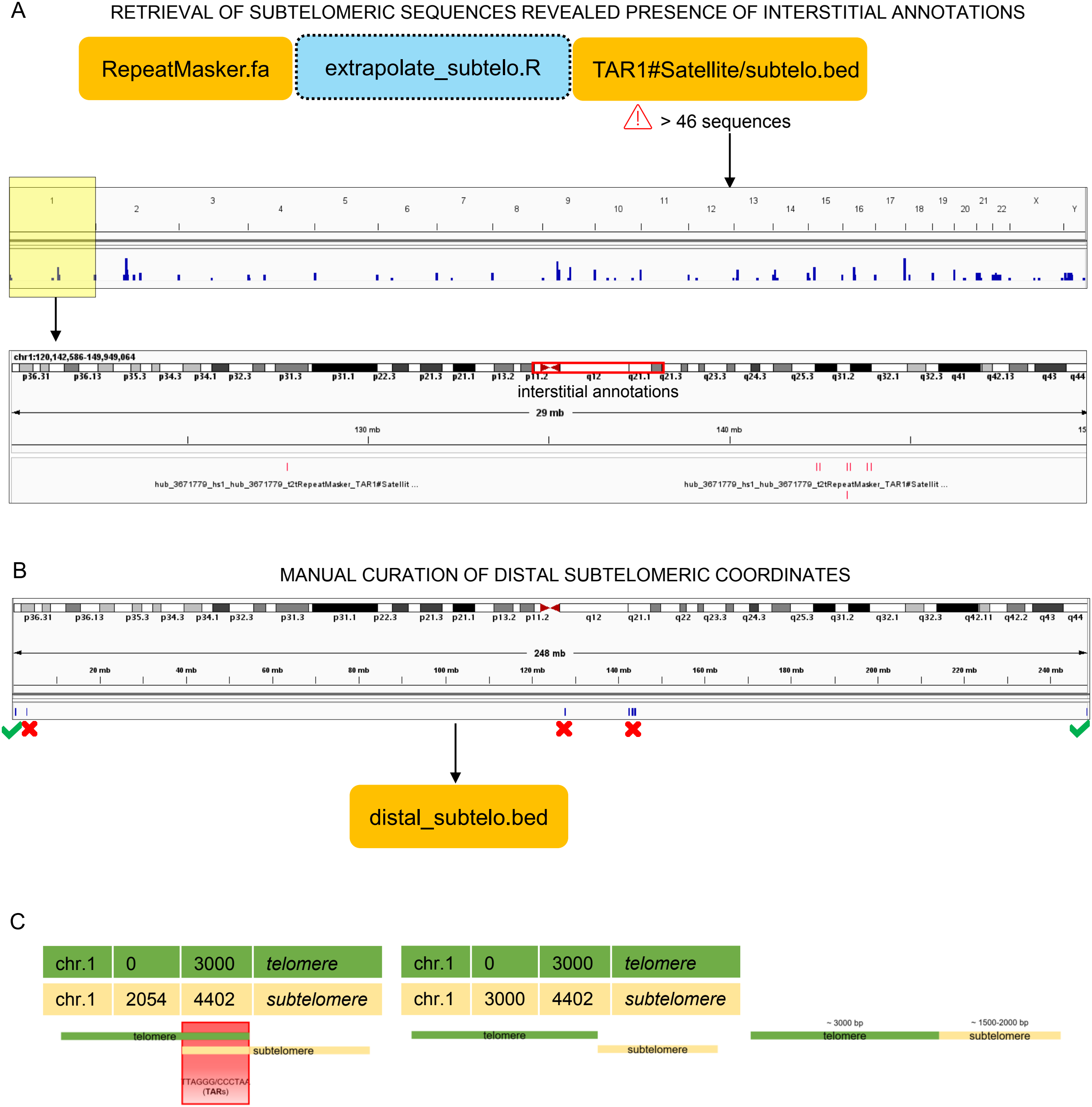
Manual linearization of overlapping telomeric and subtelomeric boundaries. **A**, Genome browser view of subtelomeric sequences (“TAR1#Satellite_subtelo”) retrieved from the T2T-CHM13 (v2.0) RMSK FASTA file through custom R code. Annotated intervals exceed the 46 expected at chromosome-terminal positions, as additional intervals were found to be localized especially within pericentromeric regions (red box). **B,** Following removal of all internal subtelomeric intervals, retained annotations are exclusively restricted to distal chromosomal regions. **C,** Schematic illustrating the coordinate adjustment applied to resolve overlap between telomeric and subtelomeric annotations arising from shared TAR motifs. Telomeric coordinates (green) were used as fixed reference points; subtelomeric intervals (yellow) were trimmed to begin immediately distal to the telomeric boundary.

**Supplementary Fig. 3.**
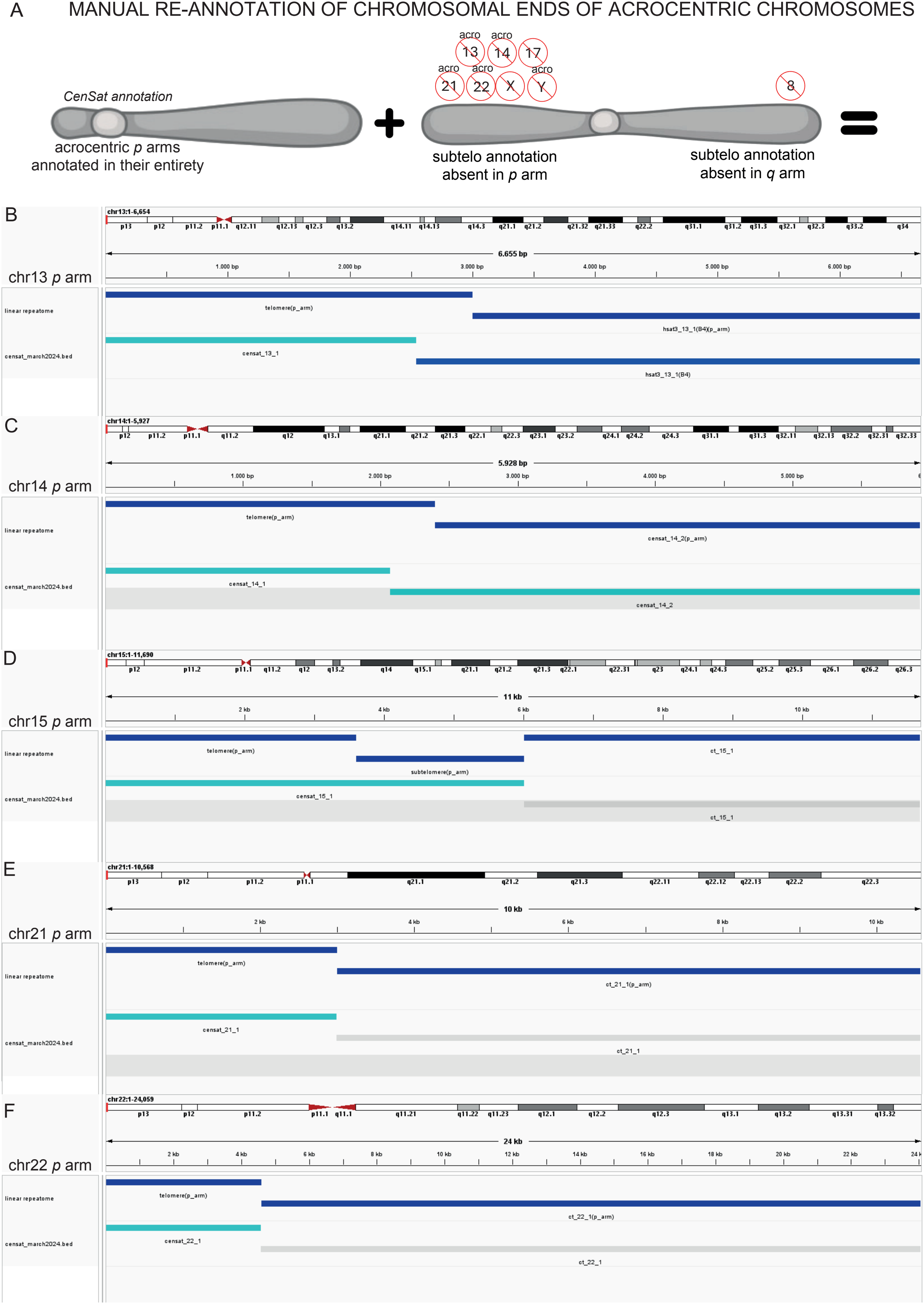
Chromosome-specific manual re-annotation of acrocentric short arm ends. **A**, Schematic of the manual re-annotation strategy applied to the *p*-arms of the five acrocentric chromosomes. CenSat annotation spans the acrocentric *p*-arm in its entirety; subtelomeric annotation is incorporated when present from the source data. Created in Bio Render (2025). **B,** Chr13 *p*-arm (1–6,654 bp) re-annotation from “CenSat” to “telomere”. Telomeric coordinates were retained as fixed anchors, and HSat3 coordinates were adjusted to begin immediately downstream. **C,** Chr14 *p*-arm (1–5,927 bp) re-annotation from “CenSat” to “telomere”. **D,** Chr15 *p*-arm (1–11,690 bp) re-annotation from “CenSat” to “telomere” and incorporation of subtelomeric interval. **E,** Chr21 *p*-arm (1–10,568 bp) re-annotation from “CenSat” to “telomere”. **F,** Chr22 *p*-arm (1–24,059 bp) re-annotation from “CenSat” to “telomere”.

**Supplementary Fig. 4.**
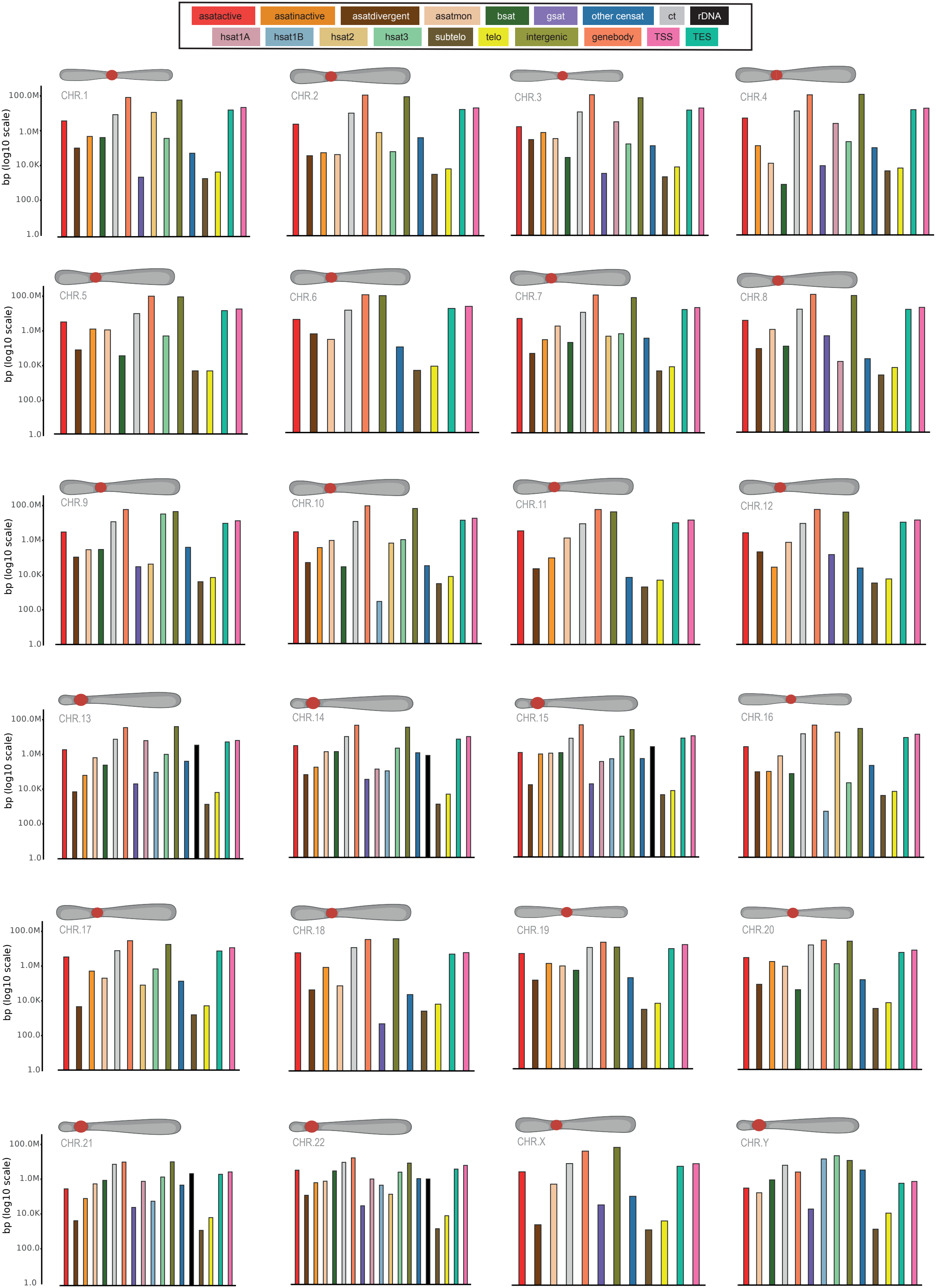
Chromosome-resolved base-pair composition of the linear annotation. Bar chart displaying the absolute base-pair size of each annotation category per chromosome.

**Supplementary Fig. 5.**
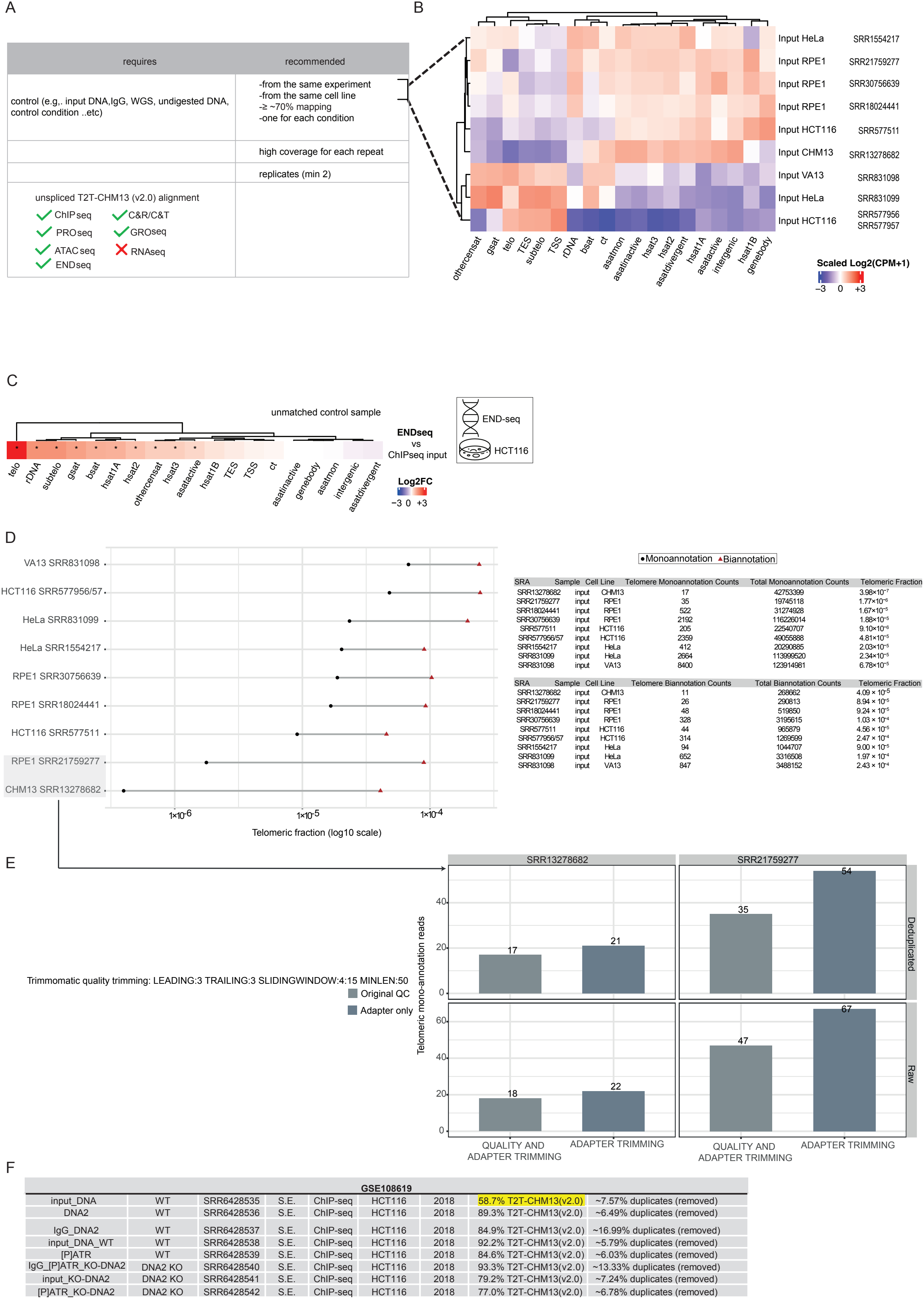
Requirements for reliable READs analysis. **A**, Summary of the required and recommended criteria for controls, assay compatibility, biological replication and mapping quality. **B,** Heatmap displaying standardized log2(CPM+1) values for a set of ChIP-seq input control samples included in this study (Supplementary Table 3), computed from mono-annotation read counts. Values are scaled across samples. Hierarchical clustering is applied to both samples (rows) and categories (columns). Color scale: blue indicates below-mean scaled values; red indicates above-mean scaled values. Input sample repeat profiles vary across independent experiments, including experiments performed in the same cell line, supporting the use of experiment-matched controls for READs enrichment analyses. **C,** Heatmap displaying log2FC values between END-seq data from untreated HCT116 cells and a surrogate HCT116 ChIP-seq input control, following the approach of Saayman et al., 2023 (Supplementary Table 3; GSE129524 + GSE35583). Log2FC values were calculated from CPM-normalized mono-annotation read counts across repeat and gene-associated categories of the T2T-CHM13 (v2.0) linear annotation. Colors indicate log2FC on a diverging scale centered at zero (red, enrichment; blue, depletion; range, −3 to +3). Asterisks (*) denote categories meeting the significance criteria (χ² test, Benjamini–Hochberg-adjusted p < 0.05 and |log2FC| > 0.58). Because the control is unmatched, differences in background repeat representation cannot be distinguished from case-specific END-seq signal. Consequently, the observed enrichment and depletion patterns cannot support reliable biological conclusions. **D,** Mono-annotation and bi-annotation telomeric fractions were quantified across nine independent ChIP-seq input control samples spanning CHM13, RPE-1, HCT116, HeLa, and VA13 cell lines. The mono-annotation telomeric fraction (black circle) was defined as the proportion of mono-annotated reads assigned exclusively to the telomeric category, whereas the bi-annotation telomeric fraction (red triangles) represents the proportion of bi-annotated reads assigned simultaneously to telomeres and one additional category of the linear annotation; values from the same library are connected by horizontal lines. Fractions are displayed on a logarithmic scale. Corresponding telomeric read counts, total mono- or bi-annotation (telo+other) counts, and calculated fractions are reported in the accompanying tables. The grey box highlights samples which showed exceptionally low mono-annotation telomeric fractions and were selected for further inspection. **E,** Bar chart displaying the number of telomeric mono-annotation reads recovered from the SRR21759277 and SRR13278682 ChIP-seq input samples under quality and adapter trimming with deduplication, adapter-only trimming with deduplication, quality and adapter trimming without deduplication, and adapter-only trimming without deduplication. Neither relaxing trimming stringency nor omitting deduplication, with READs custom findDedupIDs() implementation, substantially alters the near-complete absence of telomeric reads relative to total library size, confirming that telomeric read scarcity in this sample is not attributable to our pre-processing pipeline. **F,** Mapping rates were assessed against the T2T-CHM13 (v2.0) for GSE108619 dataset. READs recommends a minimum mapping rate of ∼70% for control samples, especially ChIP-seq input samples, because low mapping may incompletely represent the genomic background and bias enrichment estimates. An input sample mapped at only 58.7% (yellow) and the whole dataset was therefore not included in the study.

**Supplementary Fig. 6.**
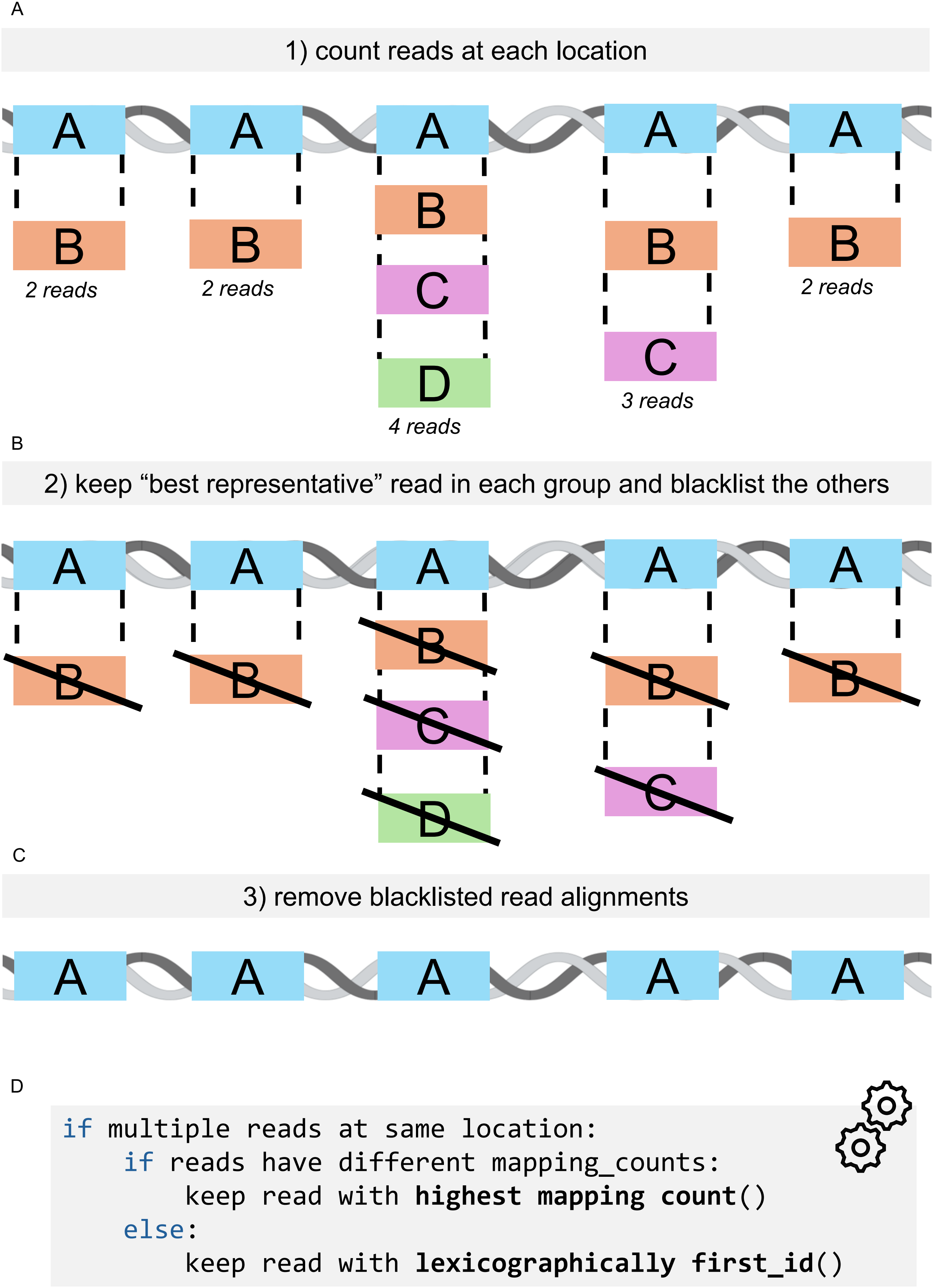
Coordinate-based deduplication logic in findDedupIDs() Schematic of the read deduplication procedure applied within READs. Created with BioRender (2025). **A,** Reads are grouped by shared genomic coordinates (chromosome, start, end, strand); the number of reads sharing each coordinate group is indicated below each stack. **B,** Within each coordinate group, a single “best representative” read is retained and all others are blacklisted. **C,** Blacklisted alignments are removed, leaving one alignment per coordinate group. Blacklisting is applied independently within each coordinate group and does not propagate to other alignments of the same read elsewhere in the genome. **D,** If there are multiple reads at a given coordinate group, the “best representative” read is the one with the highest total number of alignments across the entire sample; ties are resolved by lexicographic ordering of read identifiers

**Supplementary Fig. 7.**
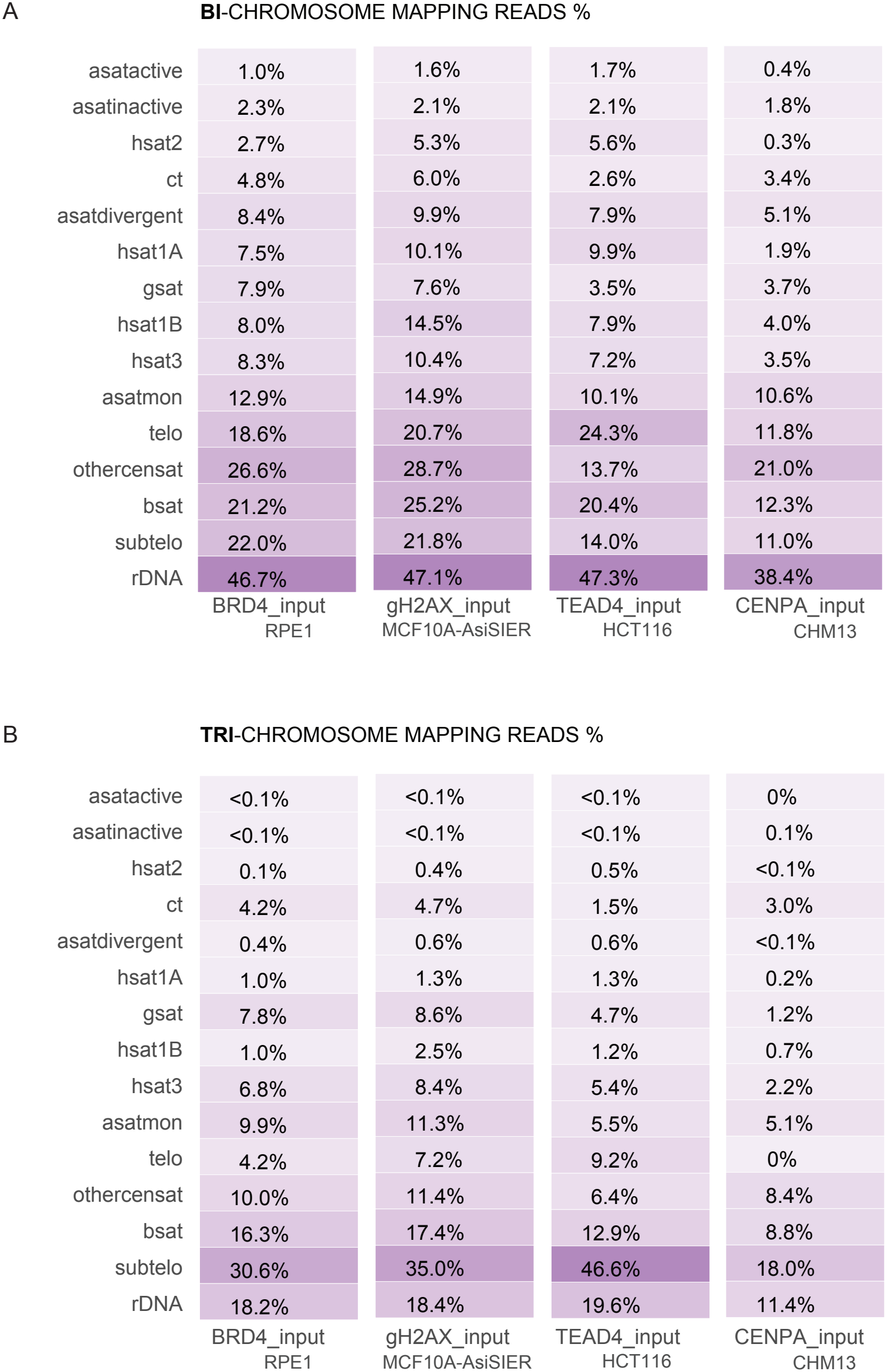
Chromosome-level bi- and tri-mapping of linear repeatome annotations across ChIP-seq input samples. **A**, Percentage of mono-annotation reads shared between exactly two chromosomes (bi-chromosome), for each linear repeatome annotation, across the same ChIP-seq input control samples as in Fig. 3D. Repeats are ordered by decreasing bi-chromosome mapping percentage. **B,** Percentage of mono-annotation reads shared between exactly three chromosomes (tri-chromosome), for each linear repeatome annotation, across the same ChIP-seq input control samples as in Fig. 3D. Repeats are ordered by decreasing tri-chromosome mapping percentage. No shared mapping was present beyond three chromosomes.

**Supplementary Fig. 8.**
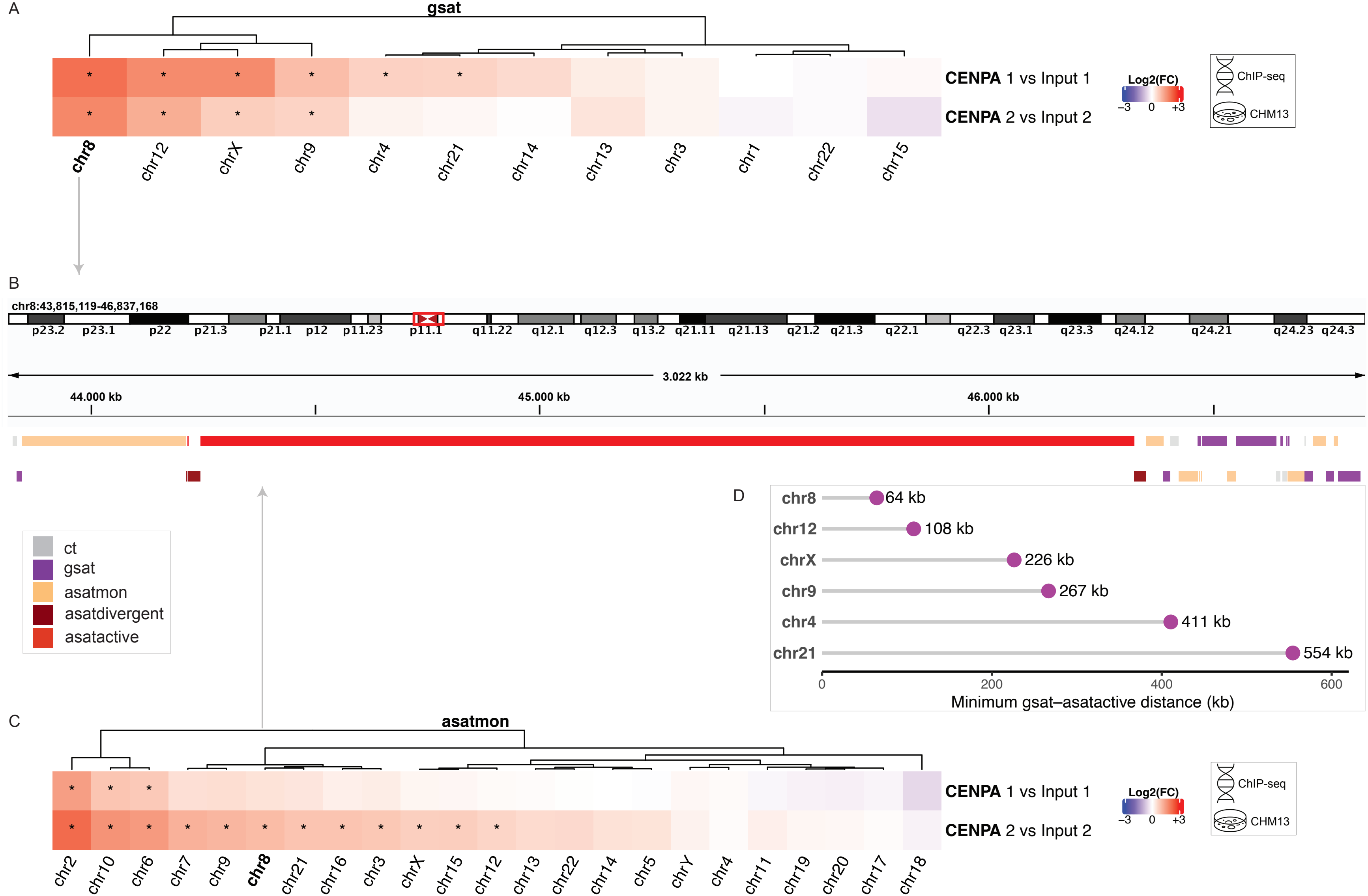
Non-canonical CENPA enrichment at gamma-satellites shows a chromosome-specific association with active alpha-satellite proximity. **A**, Heatmap displaying chromosome-specific log2FC values between CENPA ChIP-seq replicates and their matched CHM13 input controls (Supplementary Table 3; PRJNA559484). Only mono-annotation reads assigned exclusively to gamma-satellite and aligning to a single chromosome (chromosome-unique) were quantified using the chromosome-level mapping analysis (Fig. 2B,C). Log2FC per-chromosome values were calculated from CPM-normalized counts, where CPM normalization was based on the total number of mono-annotation reads in each sample across all categories. Chromosomes with four or fewer reads in all samples were excluded. Colors indicate log2FC on a diverging scale centered at zero (red, enrichment; blue, depletion; range, −3 to +3). Asterisks (*) denote chromosomes meeting the significance criteria (χ² test, Benjamini–Hochberg-adjusted p < 0.05 and |log2FC| > 0.58). **B,** Genome browser view of the chromosome 8 centromeric region, showing the genomic organization of the active alpha-satellite HOR array together with gamma-satellite and monomeric alpha-satellite blocks. **C,** Heatmap displaying chromosome-specific log2FC values between CENPA ChIP-seq replicates and their matched CHM13 input controls (Supplementary Table 3; PRJNA559484). Only mono-annotation reads assigned exclusively to monomeric alpha-satellite and aligning to a single chromosome (chromosome-unique) were quantified using the chromosome-level mapping analysis (Fig. 2B,C) Log2FC per-chromosome values were calculated from CPM-normalized counts, where CPM normalization was based on the total number of mono-annotation reads in each sample across all categories. Colors indicate log2FC on a diverging scale centered at zero (red, enrichment; blue, depletion; range, −3 to +3). Asterisks (*) denote chromosomes meeting the significance criteria (χ² test, Benjamini–Hochberg-adjusted p < 0.05 and |log2FC| > 0.58). **D,** Minimum genomic distance between gamma-satellite and active alpha-satellite HOR arrays for chromosomes showing significant gamma-satellite CENPA enrichment. For each chromosome, the distance was calculated as the shortest edge-to-edge genomic distance between any annotated gamma-satellite block and any annotated active HOR block. Chromosomes are ordered according to gamma-satellite CENPA enrichment strength.

**Supplementary Fig. 9.**
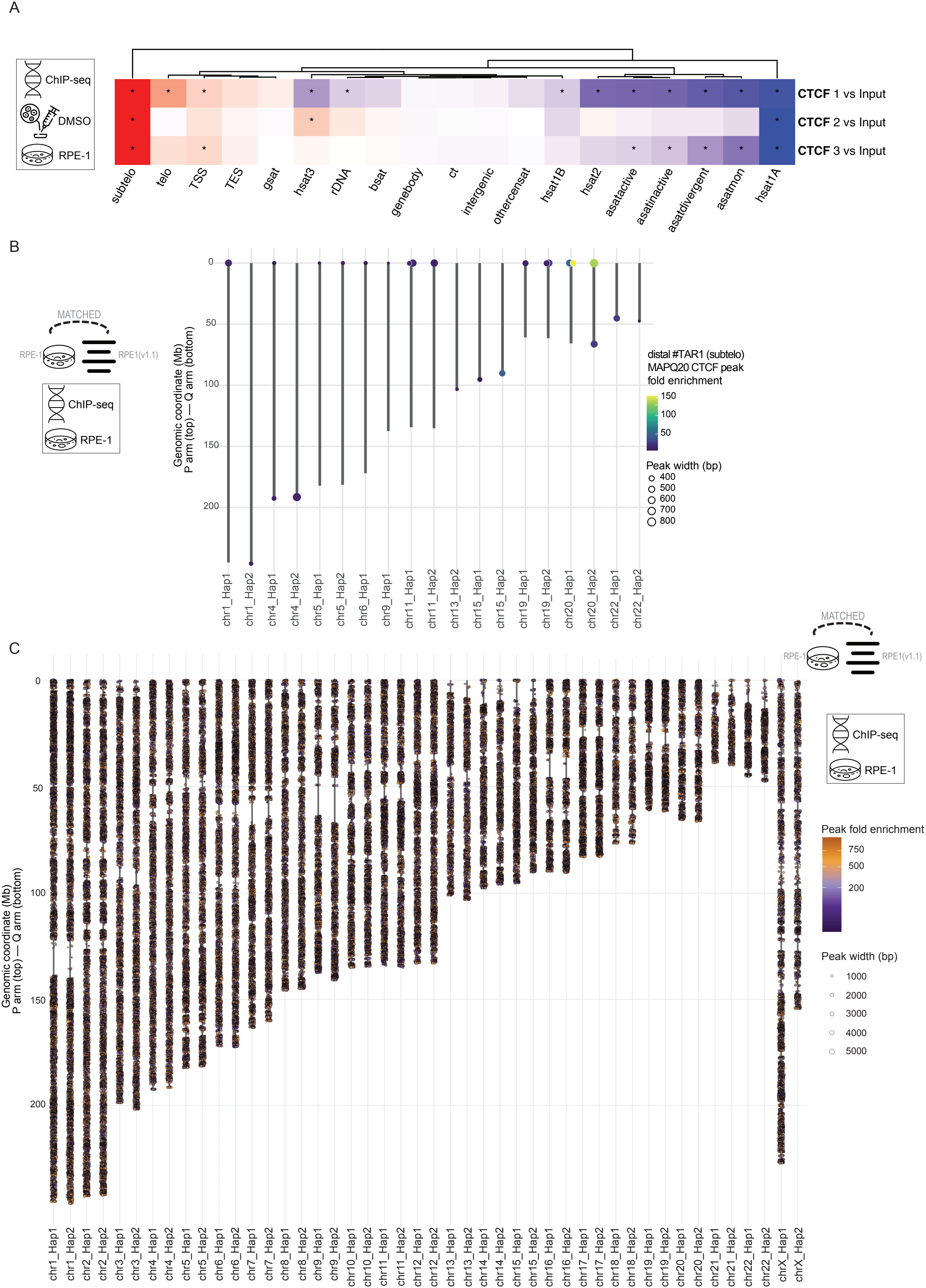
Investigation of CTCF enrichment with READs and haplotype-aware isogenomic mapping. **A**, Heatmap displaying log2FC values between CTCF ChIP-seq replicates and a single matched RPE-1 input control (GSE215318; Supplementary Table 3). Log2FC values were calculated from CPM-normalized mono-annotation read counts across repeat and gene-associated categories of the T2T-CHM13 (v2.0) linear annotation. Colors indicate log2FC on a diverging scale centered at zero (red, enrichment; blue, depletion; range, −3 to +3). Asterisks (*) denote categories meeting the significance criteria (χ² test, Benjamini–Hochberg-adjusted p < 0.05 and |log2FC| > 0.58). **B,** Chromosome-wide, haplotype-resolved view of CTCF narrow peak summits overlapping distal RMSK #TAR1 elements (subtelomeric repeats), derived from MAPQ≥20 filtered alignments of the CTCF ChIP-seq dataset and its matched RPE-1 input control (Supplementary Table 3; GSE277720), aligned to the diploid RPE1 (v1.1) genome. In the context of diploid mapping against a concatenated haplotype reference, reads receiving MAPQ≥20 scores are enriched for haplotype-discriminating alignments. Each chromosome-haplotype is represented as a vertical backbone; *p*-arm is at top and *q*-arm at bottom. Peaks are displayed as single points positioned at the peak summit coordinate. Point fill color reflects peak fold enrichment on a continuous viridis scale; point size reflects peak width in base pairs. Multiple points on a single arm indicate multiple discrete #TAR1-associated peaks whose summits are separated by distances that appear negligible at this scale. Absence of a point indicates either lack of a statistically significant CTCF narrow peak overlapping distal #TAR1 at that locus, or absence of distal #TAR1 annotation from the source data, which largely coincided with those identified during curation of the T2T-CHM13 (v2.0) linear repeatome (Supplementary Fig. 3A), likely reflecting the known difficulty of annotating highly duplicated and divergent subtelomeres (Riethman et al., 2005; Mefford & Trask, 2002; Stong et al., 2014). MAPQ≥20 filtering substantially reduced the number of detectable subtelomeric peaks relative to Fig. 4B, while retaining strong chr20*p* enrichment. **C,** Chromosome-wide, haplotype-resolved genomic view of CTCF narrow peaks of the CTCF ChIP-seq dataset and its matched RPE-1 input control (Supplementary Table 3; GSE277720), aligned to the diploid RPE1 (v1.1) genome. Each chromosome-haplotype is represented as a vertical backbone spanning from coordinate 0 to the full chromosome length, with *p*-arm at top and *q*-arm at bottom. Peaks are displayed as single points positioned at the peak summit coordinate. Point fill color reflects peak fold enrichment on a continuous viridis scale; point size reflects peak width in base pairs. A small horizontal jitter was applied to reduce overplotting. Chromosome 10 haplotype 2 and chromosome X haplotype 1 highlight CTCF enrichment across the marker chromosome present in RPE-1 cells, which contains a duplication of chromosome 10*q* translocated to the telomeric end of chromosome X (Volpe et al., 2025). Consistent with this rearrangement, CTCF peak patterns across the translocated segment on chromosome X closely mirror those observed at the corresponding region of chromosome 10.

**Supplementary Fig. 10.**
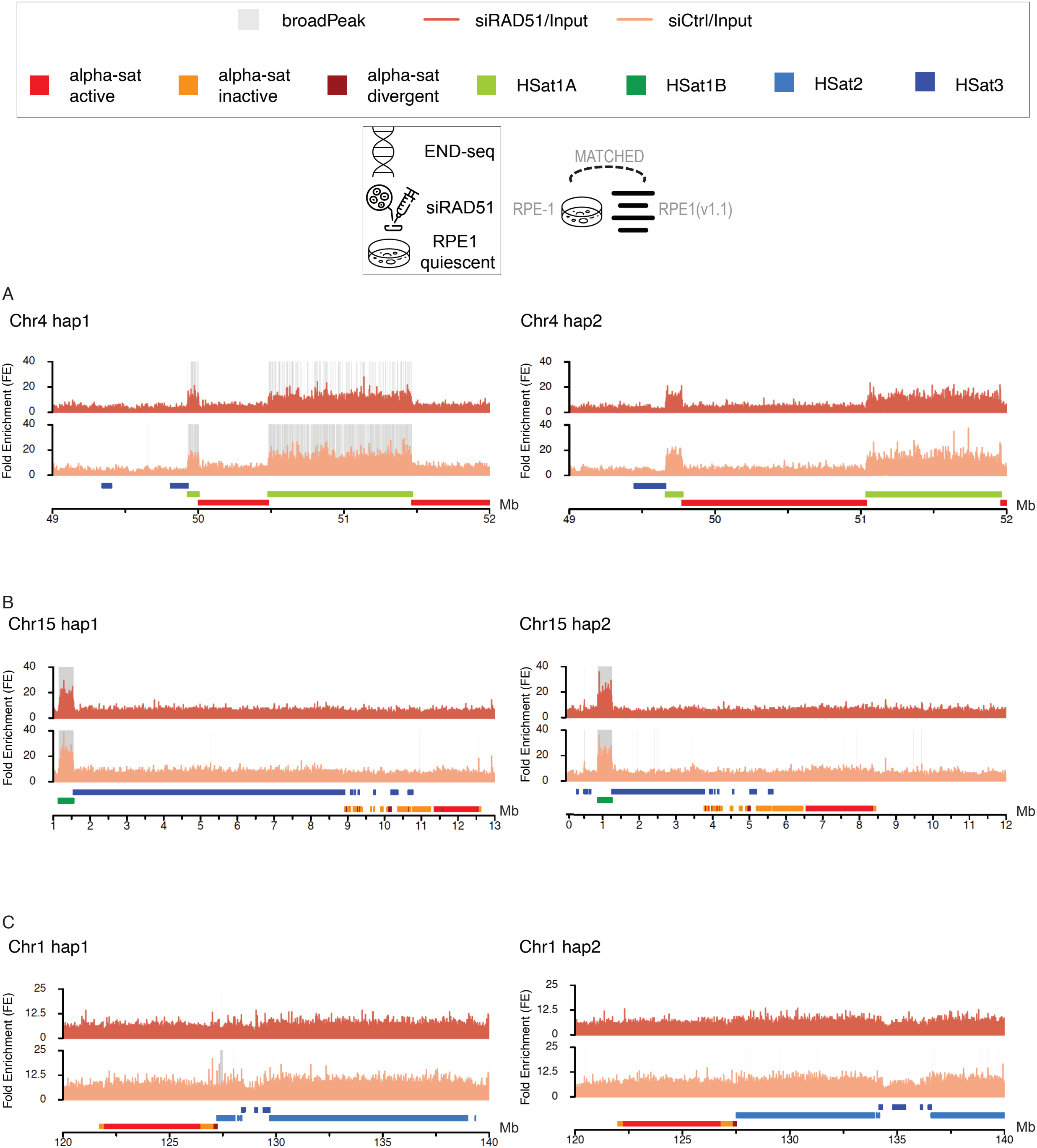
Haplotype-resolved END-seq analysis validates READs-defined DSB hotspots. **A**, Chromosome 4 region in RPE1 (v1.1) haplotype 1 (top; chr4_hap1:49,000,000-52,000,000) and haplotype 2 (bottom; chr4_hap2:49,000,000-52,000,000). **B**, Chromosome 15 region in haplotype 1 (top, chr15_hap1:1,000,000-13,000,000) and haplotype 2 (bottom; chr15_hap2:0-12,000,000). **C**, Chromosome 1 region in haplotype 1 (top; chr1_hap1:120,000,000-140,000,000) and haplotype 2 (chr1_hap2:120,000,000-140,000,000). In all panels, tracks show END-seq fold enrichment over the matched input control for siCTRL and siRAD51 (PRJNA885500; Supplementary Table 3). Grey shading indicates significantly enriched broad peaks (q < 0.01). Annotations of the repetitive arrays of interest are shown below the tracks.

