## Supplementary Tables 1-5 for "Repeat Enrichment Analysis of sequencing Datasets (READs) identifies transcription and repair dynamics of human satellites": SupplementaryTablesLegends.pdf

**Supplementary Table 1**

Chromosome-level base-pair composition of the 19 annotation categories of the linear annotation reference used in READs.

**Supplementary Table 2**

Percentage nucleotide content for six pairwise combinations (C+A, C+G, C+T, T+A, T+G and G+A) across the linear repeatome, calculated as the sum of the corresponding nucleotide counts divided by the total sequence length and multiplied by 100.

**Supplementary Table 3**

Short read sequencing datasets used in this study with read processing statistics.

**Supplementary Table 4**

Alignment statistics for CENPA ChIP-seq dataset (PRJNA559484) benchmarked with Subread (v2.0.6) and STAR (v2.7.11b) under progressively optimized repetitive-read mapping parameters.

**Supplementary Table 5**

Benchmarking READs findDedupIDs versus Picard MarkDuplicates (v2.25.1) on a subset of datasets.
